# Not Just Passengers: Shotgun Metagenomics Indicates Structured Tumour-Associated Microbiome in Non-Small Cell Lung Carcinoma

**DOI:** 10.64898/2026.12.04.771359

**Authors:** Suyash Devgan, Tuhin Chakraborty, Kaustar Yadav, Hanuman Prasad Sharma, Sanjeev Lalwani, Sunil Kumar, Avik Sengupta, Rahul Kumar, Deepali Jain

## Abstract

Non-small cell lung carcinoma (NSCLC) is the leading cause of cancer-related deaths worldwide. Although the lung microbiome has been linked to NSCLC biology, it remains unclear whether reported microbial signals are truly tumour-associated or reflect background airway microbiota. To address this, we performed shotgun metagenomic sequencing of microbial DNA extracted from resected tumour and matched normal-adjacent lung tissue from NSCLC patients recruited at a tertiary healthcare centre in New Delhi, India, along with healthy-donor lung controls. Taxonomic and functional profiles were generated using Woltka and HUMAnN3, followed by a three-step taxonomic filtering strategy to remove healthy control-enriched taxa and shared disease-associated background signals before paired differential abundance, compositional, phylogenetic, network, and pathway analyses. The filtered paired analysis identified a small but reproducible set of tumour-enriched microbial taxa that distinguished tumour tissue from matched normal-adjacent tissue. These taxa were not randomly distributed across the microbial phylogeny, but grouped into coordinated tumour-associated clades that were elevated across most patient pairs. Tumour tissue also showed a denser co-occurrence network, with tumour-associated taxa occupying more central positions, and these clades were linked to functional programmes distinct from those associated with normal tissue. Together, these findings suggest that the NSCLC tumour microenvironment supports a structured and functionally coherent microbial community rather than a passive collection of colonising microbes. This study also highlights the value of paired resection-based sampling for identifying tumour-associated microbial signals in low-biomass lung tissue.

## Introduction

The lung was historically considered sterile because it was thought to be an inhospitable environment for microbial colonisation (Li et al., 2024). However, culture-independent sequencing approaches have shown that healthy lungs contain a low-biomass but ecologically organised microbial community (Natalini et al., 2023, p. 223). Unlike the gut or oral cavity, the lung microbiome is shaped by a balance between continual microbial immigration from the upper respiratory tract and strong airway clearance mechanisms, including mucociliary movement, cough reflexes, alveolar macrophages, and antimicrobial surfactant activity (Dickson & Huffnagle, 2015, p. 2). Although microbial biomass in the lung is low, these communities are not biologically inactive. They can influence host responses through immune modulation, inflammation, and local tissue interactions (Fluckiger et al., 2020; Wang, D., et al., 2021; Najafi et al., 2021; Najafi et al., 2023; Zhao et al., 2025).

Alterations in the lung microbiome have been linked to several respiratory diseases, including asthma, chronic obstructive pulmonary disease, bronchiectasis, pneumonia, and COVID-19 (Yi et al., 2022). In lung cancer, microbial changes have been proposed to contribute to carcinogenesis through chronic inflammation, immune modulation, and changes in the tumour microenvironment (Wong-Rolle et al., 2021, p. 429; Wang, D., et al., 2021; Najafi et al., 2021). The lung microbiome may also influence therapeutic response, including response and resistance to immunotherapy in NSCLC (Li et al., 2024, p. 31; Zhao et al., 2025). However, interpretation of lung microbiome studies remains challenging because respiratory microbial communities are strongly influenced by lifestyle, geography, diet, circadian rhythm, and ambient air quality (Lin et al., 2023; Yi et al., 2022; Zhao et al., 2025). In addition, different sampling sites within the respiratory tract can capture different microbial signals, and bronchoscopy-derived samples may be affected by upper-airway contamination (Bingula et al., 2020; Zheng et al., 2021, p. 11736).

Geographic and environmental context is particularly important in lung microbiome research. Most lung cancer microbiome studies have been performed in Western or Chinese cohorts, where environmental exposures, pollutant profiles, and dietary patterns may differ from those in India (Brooks et al., 2018; Chotirmall et al., 2017, p. 244; Vogtmann & Goedert, 2016, p. 237). India is exposed to high levels of ambient air pollution, with particulate matter concentrations in many large cities frequently exceeding World Health Organization standards (Gordon et al., 2018, p. 107). As the lung microbiome is directly exposed to inhaled particles and gases, NSCLC patients in India may harbour microbial communities that differ from those reported in other populations (Wang, L., et al., 2018). Studying the Indian lung tumour microbiome is therefore important not only for representation, but also for understanding whether lung cancer-associated microbial signatures reflect shared tumour biology or cohort-specific environmental influences.

A key challenge in this field is distinguishing tumour-associated microbial signals from background airway microbiota and general disease-associated dysbiosis. A tumour-relevant microbiome signal should not only be detectable within tumour tissue, but should also show reproducible enrichment relative to matched non-malignant lung tissue from the same patient (Peters et al., 2022). Many previous studies were not designed to make this distinction because they used unpaired case-control comparisons or respiratory sampling methods that may capture upper-airway organisms. A paired tumour-versus-normal design using resected tissue provides a stronger framework for identifying microbes associated with the tumour microenvironment while controlling for inter-patient variation.

Another important question is whether tumour-associated microbes behave as isolated taxa or as coordinated microbial groups. In microbiome studies, phylogenetically related taxa may share ecological traits or metabolic capacities, making clade-level analysis a useful way to move beyond single-taxon associations. At the same time, phylogeny is not a perfect proxy for function because horizontal gene transfer and convergent niche adaptation can separate evolutionary relatedness from metabolic potential (Najafi et al., 2023). Therefore, if tumour-associated taxa form repeatable phylogenetic clades, show coordinated abundance patterns, and are linked to distinct pathway programmes, these clades may provide more stable biological units for interpreting the tumour microbiome.

In this study, by employing metagenomic sequencing of paired NSCLC tumour and normal-adjacent lung tissue, with healthy-donor lung controls, we characterise the tumour-associated microbiome in an Indian patient cohort. We asked whether NSCLC tumours harbour reproducible microbial taxa that are distinct from background lung microbiota, whether these microbial taxa organise into coordinated phylogenetic clades, and whether these clades are associated with distinct functional pathway programmes. By combining paired differential abundance analysis, compositional ordination, phylogenetic grouping, co-occurrence networks, and pathway integration. With the aim to understand the NSCLC tumor microbiome, we showed that the NSCLC tumor microbiome represents a structured and functionally coherent microbial community.

## Materials and Methods

### Study Design, Sample Collection and Sequencing

We prospectively collected surgically resected lung tissue from 13 NSCLC patients at a tertiary healthcare institution in New Delhi, India, including paired tumour (T) and normal-adjacent tissue (NAT) from each patient (PBS01-PBS13; Table 1). Patients histology were squamous cell carcinoma (n = 6), adenocarcinoma (n = 5), large cell neuroendocrine carcinoma (n = 1) and neuroendocrine tumour (n = 1); median age was 61 years and the cohort was predominantly male (12/13). Six healthy-control lung samples (HC1-HC6) were obtained from trauma donors, predominantly road-accident deaths, with no known chronic pulmonary disease or malignancy reported during post-mortem; these donors were younger (median 25 years among the five controls with age recorded in Table 1) and mostly male (four of five controls with sex recorded in Table 1), and were included to separate tumour-specific from baseline lung signals. Specimens were stored at 4 °C until extraction. The study was approved by the Institutional Ethics Committee (IEC-964/13.01.2023, RP-04/2023).

**Table 1:** Sample Characteristics.

| **Sample ID** | **Age** | **Sex** | **Histopathological Classification** |
|---|---|---|---|
| PBS01 | 72 | M | Squamous Cell Carcinoma |
| PBS02 | 65 | M | Adenocarcinoma |
| PBS03 | 63 | M | Adenocarcinoma |
| PBS04 | 59 | M | Squamous Cell Carcinoma |
| PBS05 | 65 | M | Large Cell Neuroendocrine Carcinoma |
| PBS06 | 72 | M | Squamous Cell Carcinoma |
| PBS07 | 63 | M | Squamous Cell Carcinoma |
| PBS08 | 61 | F | Adenocarcinoma |
| PBS09 | 26 | M | Neuroendocrine Tumour |
| PBS10 | 56 | M | Adenocarcinoma |
| PBS11 | 57 | M | Squamous Cell Carcinoma |
| PBS12 | 56 | M | Adenocarcinoma |
| PBS13 | 57 | M | Squamous Cell Carcinoma |
| HC 1 | 25 | M | Healthy Control |
| HC 2 | 35 | M | Healthy Control |
| HC 3 | 25 | M | Healthy Control |
| HC 4 | 23 | F | Healthy Control |
| HC 5 | 58 | M | Healthy Control |
| HC 6 | 27 | M | Healthy Control |

For each sample, 20-50 mg of solid tissue was mechanically homogenised. The homogenised slurry was used for microbial DNA extraction with the QIAamp DNA Microbiome Kit (Cat No. 51904, Qiagen, USA) using host DNA lysis and Benzonase depletion, a workflow optimised and adapted for low-biomass solid tissue after earlier archived-tissue approaches gave fragmented, low-yielding microbial DNA. DNA was quantified by Quantus fluorometer (Promega, Germany). Libraries were prepared with QIAseq FX chemistry and sequenced on an Illumina NovaSeq 6000 (2×150 bp, 300-400 bp inserts) to a median depth of 11.8 Gbp per sample across the 32 specimens.

### Data Preprocessing

Raw reads were quality-trimmed with Trimmomatic v0.39 (Bolger et al., 2014), a paired-end read-trimming tool, to remove adapter and low-quality bases (<Q30). Trimmed reads were aligned to the human reference genome (GRCh38 [GCA_000001405.15]) using the short-read aligner Bowtie2 v2.4.5 (--very-sensitive) (Langmead & Salzberg, 2012) and the unmapped reads were retained as non-human reads. Read quality was assessed with FastQC (Simon Andrews, 2010), which provides per-sample quality reports, and MultiQC (Ewels et al., 2016), which combines these reports for comparison across samples.

### Taxonomic and Functional Profiling

Taxonomic profiling of the retained reads was performed using the alignment-based metagenomic classifier Woltka v0.1.4 (Q. Zhu et al., 2022) and the Web of Life (WoL) reference database (Q. Zhu et al., 2019), a curated collection of bacterial and archaeal genomes (release 2.0), with the curated GTDB R207 taxonomy (Parks et al., 2022). Bowtie2 v2.4.5 was used to align the retained reads against the WoL database, and Woltka v0.1.4 was used for operational genomic unit (OGU)-based read classification. The resulting OGU profiles were summarised at the genus and species levels, and counts were normalised to reads per million (RPM), with raw integer counts retained separately for DESeq2 (Love et al., 2014), a count-based method for differential-abundance analysis.

Functional profiling was performed using HUMAnN3 v3.7 (Beghini et al., 2021), a pipeline for profiling microbial gene families and metabolic pathways. Host-depleted microbial reads were mapped to UniRef90 (Suzek et al., 2015) gene families (uniref90_annotated_v201901b_full) using DIAMOND (Buchfink et al., 2015), an aligner for translated read-to-protein searches (v2.0.15; blastx with default sensitivity, --top 1, --outfmt 6 and an E-value threshold of 1.0; HUMAnN filtering thresholds of 80% identity, 90% query coverage and 50% aggregate reference-gene coverage), and abundances were normalised as copies per million (CPM) reads. Gene-family profiles were regrouped to KEGG Orthology (KO) (HUMAnN utility mapping build v201901b]), and MetaCyc pathway abundances were inferred by HUMAnN3 using its MinPath-based pathway reconstruction step, which identifies a minimal set of pathways supported by the detected functions. KEGG pathway abundances were then derived from KO profiles using KEGGREST (Tenenbaum, 2017), an R interface for retrieving KEGG annotations and mappings (KEGG 118.0 KO-to-pathway crosswalk).

### Taxonomic Filtering to Retain Tumour-Specific Microbial Signals

To identify microbes specifically associated with tumour tissue, taxonomic profiles were filtered in three steps before conducting differential abundance analysis. This was done to identify taxa (genera and species) enriched or depleted in tumour versus normal samples. Here, each “contrast” refers to a differential abundance comparison between two groups, such as tumour-versus-normal, tumour-versus-control, or normal-versus-control.

In step 1, taxa showing higher abundance in controls than in both tumour and normal-adjacent tissues were removed as likely background or signals related to normal lung colonisation rather than tumour-associated microbes. In step 2, taxa enriched in both tumour-versus-control and normal-versus-control contrasts were also removed, as they likely reflected general disease-associated dysbiosis rather than tumour-specific changes. In step 3, taxa were retained if they were detected in at least three tumour samples or at least three normal-adjacent samples. Before fitting the paired DESeq2 models, genera and species with fewer than 10 total raw reads across the 26 samples from the 13 matched tumour-normal pairs were excluded from their respective models.

Genera removed in step 2 were reassessed using paired tumour-versus-normal DESeq2 testing, effect-size distributions and comparisons of mean RPM between tumour and normal-adjacent tissues.

### Differential Abundance Analysis

Differential abundance analysis was performed at both genus and species levels to identify taxa that differed between tumour and matched normal-adjacent tissues. As samples were paired (13 tumour-normal pairs), patient pairing was included to control for inter-individual variation. Taxa retained after step 3 filtering were used for differential abundance analysis. Two complementary methods were used i.e., DESeq2 v1.42 with a paired design, where Patient was included as a fixed effect, and ANCOM-BC2 v2.4 (Lin & Peddada, 2024) with patient included as a random effect. By combining outputs from both a count-based paired model and a compositional approach that accounts for patient variability, we explored sample-specific differences between tumor and normal tissues. Taxa with paired DESeq2 p < 0.05 were considered nominally significant, and ANCOM-BC2 effect estimates were used to assess the direction of change.

### Diversity And Community Composition Analysis

Diversity and compositional analyses were performed on tumour and matched normal samples at both genus and species levels. Alpha diversity was assessed using observed taxonomic richness, the Shannon diversity index (Shannon, 1948) and inverse Simpson index (Simpson, 1949), and paired tumour-normal differences were tested using paired Wilcoxon tests (Wilcoxon, 1945). For compositional analysis, taxonomic count data from tumour and matched normal samples were transformed using centred log-ratio (CLR) transformation, and Aitchison distances were calculated (Aitchison, 1982). PCoA was used (Gower, 1966) to visualise tumour-normal community structure using both all post-filter taxa and the nominally significant DESeq2 taxa subset. To test tumour-normal separation while accounting for inter-patient variation, db-RDA was performed (Legendre & Anderson, 1999) with tissue group as the constrained term and patient identity as the conditioning term. Significance was assessed using PERMANOVA with 999 permutations (Anderson, 2001). To evaluate agreement between ordination and differential abundance results, CAP1 taxon loadings (Anderson & Willis, 2003) were correlated with ANCOM-BC2 effect sizes across all taxa and across the DESeq2-significant subset.

### Taxonomy-Derived Grouping and Clade Coherence

To investigate whether genera strongly associated with tumour–normal separation were taxonomically related, genera with absolute CAP1 loadings ≥ 0.10 were selected from the db-RDA results. CAP1 loadings indicate the direction and magnitude of each genus’s association with the constrained ordination axis representing tumour-normal differences (Anderson & Willis, 2003). Therefore, this threshold was used to remove taxa with near-zero loadings, which contributed little to the separation, and to retain taxa with clear tumour- or normal-associated directionality for downstream taxonomy-derived grouping. A taxonomy-derived tree was constructed using NCBI classifications (Cox et al., 2025).

The selected genera were grouped using UPGMA clustering of cophenetic distances from the taxonomy-derived tree (Paradis & Schliep, 2019) at a cut height of 3.0, with unresolved genera attached as an unresolved star subtree. Clades containing only positive CAP1-loading genera were considered tumour-associated, clades containing only negative CAP1-loading genera were considered normal-associated, and clades containing both directions were treated as mixed.

To test whether genera within the same clade showed coordinated abundance patterns, intra-clade coherence was calculated as the mean absolute Spearman correlation among all genus pairs within each clade, using CLR-transformed abundances across tumour and normal samples (Martiny et al., 2025). Inter-clade coherence was calculated as the mean absolute Spearman correlation between genera in a given clade and genera outside that clade, to determine whether each clade was more internally coordinated than with the broader microbial community (Hong et al., 2025).

### Co-occurrence Networks and Patient-Level Consistency

Co-occurrence networks were constructed using CLR-transformed abundances (Aitchison, 1982) of all loading-qualified genera, with taxon pairs represented as edges when the absolute Spearman correlation was ≥ 0.40. A combined network across all 26 tumour and normal samples was first used to identify highly connected taxa by node degree (Antonov et al., 2023). Separate tumour-only and normal-only networks were then built to classify edges as tumour-specific, normal-specific, or shared. Edge selection used this correlation threshold; no edge-level p-value or FDR criterion was applied. Patient-level consistency of tumour-associated clades was assessed using pair-centred CLR scores, recording the number of patient pairs in which the tumour clade score exceeded the matched normal score.

### Clade Associations with Functional Pathways

To link taxonomic groups with microbial functions, summed member-genus CLR scores were correlated with community-level KEGG and MetaCyc pathway CPM values using Spearman correlation across 26 tumour and normal-adjacent samples from 13 matched patient pairs. Genus CLR values used a pseudocount of 0.5 and a CLR basis comprising all genera retained after taxonomic filtering. Pathways with prevalence ≥ 40% were ranked by variance, retaining up to 300 pathways per database. Two-sided correlation p-values were calculated using a t approximation with 24 degrees of freedom, and Benjamini-Hochberg correction (Benjamini & Hochberg, 1995) was applied within each taxonomic group and database across all pathways retained for correlation testing. These pooled correlation tests did not condition on patient identity. Tumour-versus-normal pathway shifts were tested separately using paired Wilcoxon signed-rank tests across 13 patient pairs. For the MetaCyc pathway-shift tests, BH correction was applied across all unstratified pathways tested. Clade-correlation q-values are distinct from paired pathway-shift q-values.

## Results

### Taxonomic Filtering Defines the Retained Genus and Species Sets

The initial taxonomic profiles comprised 910 genera and 1,725 species. step 1 removed 123 genera and 168 species whose mean abundance was higher in healthy controls than in both tumour and normal-adjacent tissues, leaving 787 genera and 1,557 species. Step 2 removed a further 242 genera and 493 species that were enriched in both tumour and normal-adjacent tissues relative to healthy controls, leaving 545 genera and 1,064 species. Prevalence filtering subsequently excluded 11 genera and 16 species, yielding retained sets of 534 genera and 1,048 species (Figure 1A-B).

**Figure 1:**
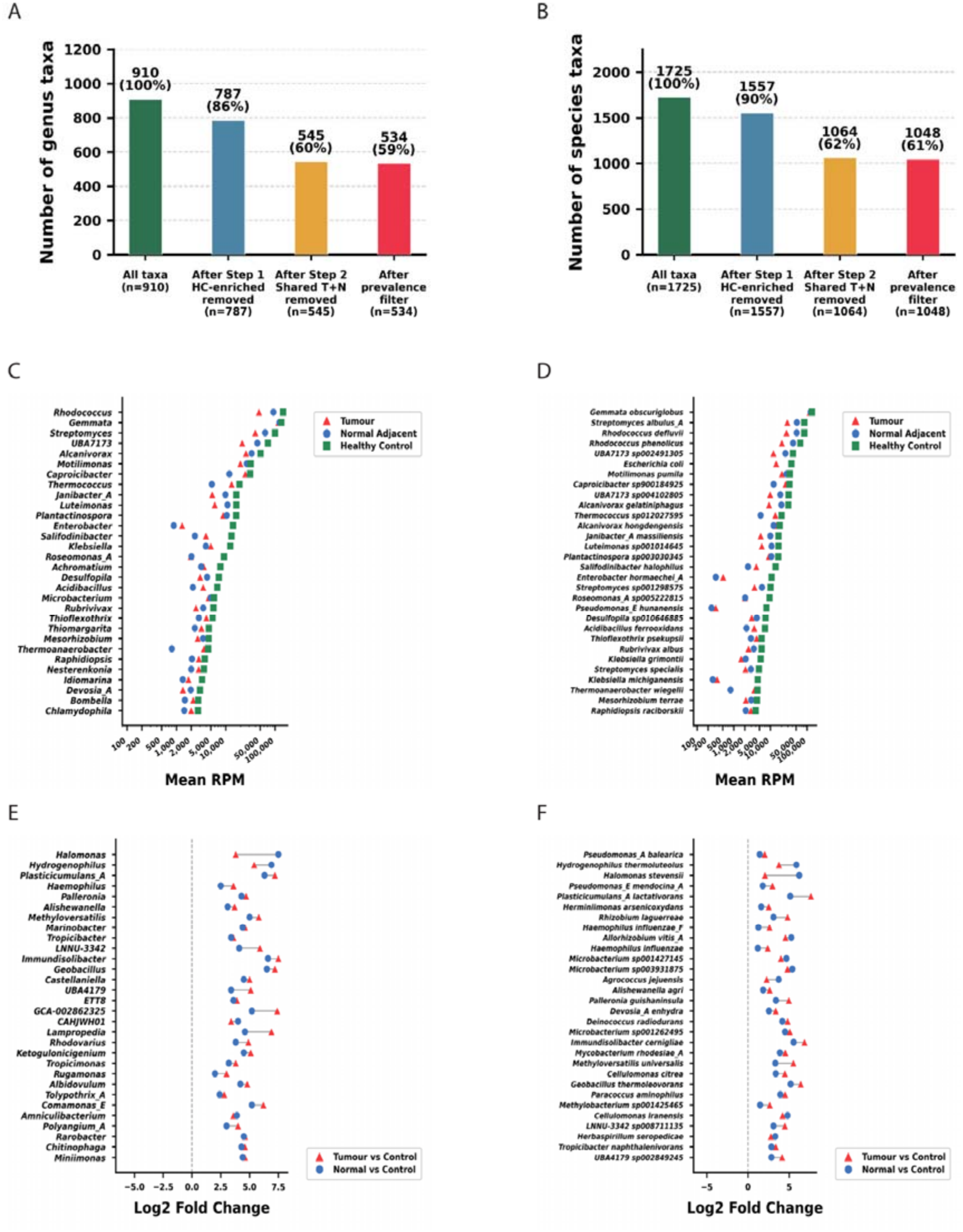
Three-step taxonomic filtering in NSCLC. (A) Three-step filtering cascade applied at the genus level, showing the number of taxa retained after removal of healthy control-enriched taxa, shared tumour-plus-normal disease-associated taxa, and low-prevalence features. (B) Three-step filtering cascade applied at the species level, showing the number of taxa retained after the same filtering steps. (C) Top genera removed at Step 1. Taxa were excluded when their mean abundance in healthy controls exceeded that in both tumour and normal-adjacent tissue, thereby removing background control-lung microbiome features. (D) Top species removed at Step 1, using the same exclusion criterion as in panel C. (E) Top genera removed at Step 2. Taxa significantly enriched in both tumour and normal-adjacent tissue relative to healthy controls were excluded to remove shared disease-associated background signals. (F) Top species removed at Step 2, using the same exclusion criterion as in panel E.

Representative genera and species removed in step 1 showed higher mean RPM in healthy controls than in both tumour and normal-adjacent tissues (Figure 1C-D). Representative taxa removed in step 2 showed positive fold changes in both tumour-versus-control and normal-versus-control comparisons, consistent with shared disease-associated enrichment in tumor and normal-adjacent tissues (Figure 1E-F).

Re-testing the genera removed in step 2 using the paired TvN design showed that 97.9% showed no statistically significant difference (p ≥ 0.05) between tumour and normal-adjacent tissues, supporting minimal loss of tumour-specific signal (Supplementary Figure S1A). Tumour-versus-normal log2 fold changes were concentrated near zero, with 237 of the 242 removed genera (97.9%) falling within |log2FC| < 1 (Supplementary Figure S1B). Mean RPM values were broadly similar between tumour and normal-adjacent tissues, with most removed genera lying close to the equal-abundance diagonal (Supplementary Figure S1C). Most removed genera also showed small tumour-versus-normal effect sizes despite enrichment relative to healthy controls, consistent with shared disease-associated changes (Supplementary Figure S1D).

### Paired Differential Abundance Identifies Tumour-Enriched Microbial Signatures

After taxonomic filtering, 534 genera were retained for differential abundance analysis between tumour and matched normal-adjacent tissues using paired DESeq2 and ANCOM-BC2 models. Following the DESeq2 total-read filter, 531 genera were tested with the paired DESeq2 model. Paired DESeq2 identified 22 nominally significant genera at DEseq2 p < 0.05, representing 4.1% of the filtered genus set. Of these, 17 genera were enriched in tumour tissue and 5 were enriched in matched normal-adjacent tissue (Table 2; Figure 2A-C). Figure 2 combines ANCOM-BC2 natural-log fold changes with paired DESeq2 p-values.

**Figure 2:**
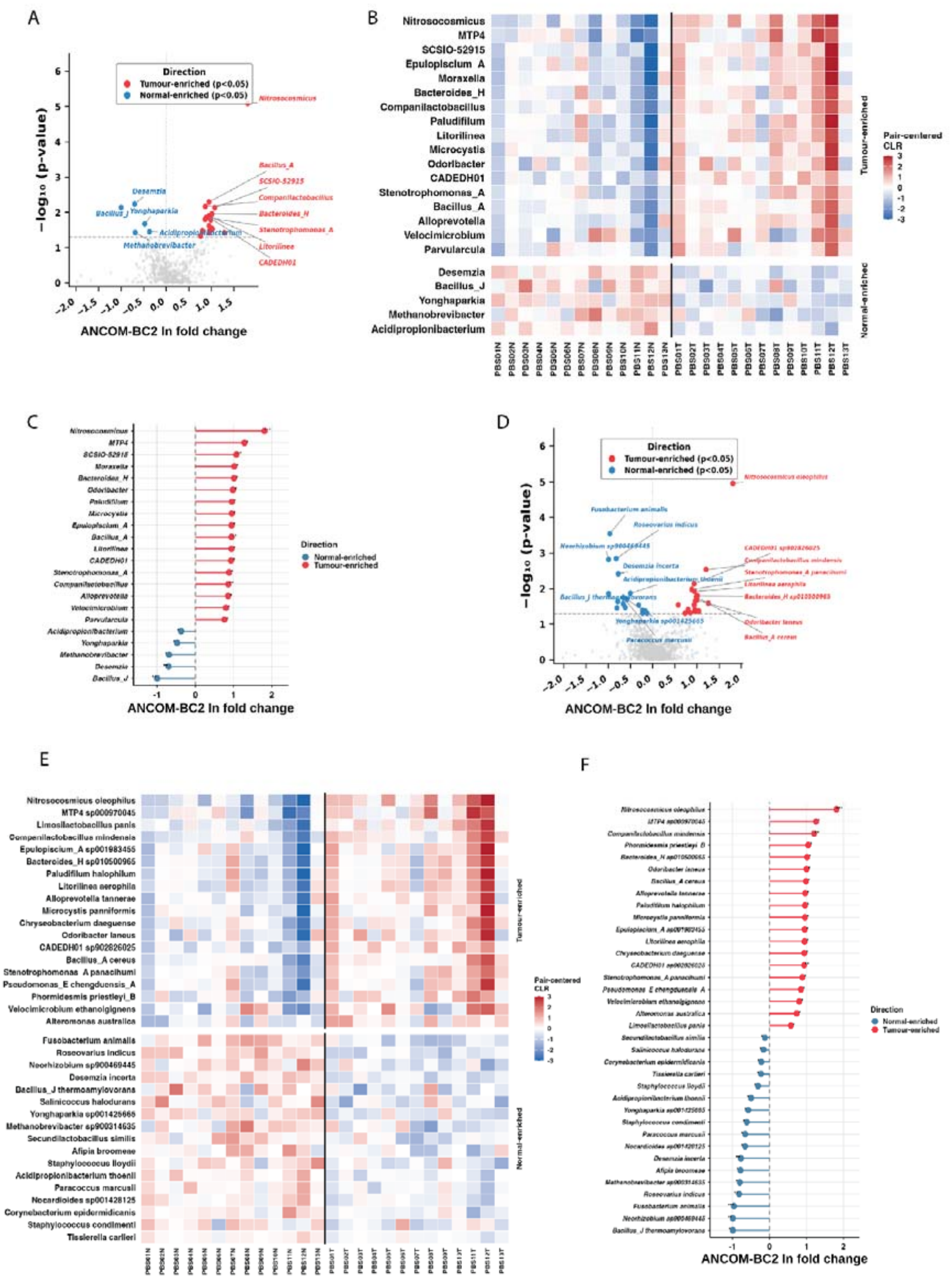
Paired tumour-versus-normal differential abundance at the genus and species levels in NSCLC. (A) Volcano plot of paired tumour-versus-normal differential abundance testing for the retained genera, showing ANCOM-BC2 natural-log fold change on the horizontal axis and −log10 of the paired DESeq2 p-value on the vertical axis. (B) Pair-centered CLR heatmap of nominally significant genera identified by DESeq2 p < 0.05, including 17 tumour-enriched genera and 5 normal-enriched genera, across 13 paired samples. For each genus within each patient pair, CLR abundance was re-centered to the pair mean: pair-centered CLR = CLR_sample − (CLR_tumour + CLR_normal)/2. Positive values indicate abundance above the matched-pair baseline and negative values indicate abundance below it, thereby highlighting within-patient tumour or normal enrichment independent of patient-specific baseline abundance. (C) Lollipop plot showing ANCOM-BC2 effect sizes for the same nominally significant genera as natural-log fold changes. Red points indicate tumour-enriched genera and blue points indicate normal-enriched genera. Positive values represent higher abundance in tumour, whereas negative values represent higher abundance in normal-adjacent tissue. (D) Volcano plot of paired tumour-versus-normal differential abundance testing for the retained species, showing ANCOM-BC2 natural-log fold change on the horizontal axis and −log10 of the paired DESeq2 p-value on the vertical axis. Red points denote tumour-enriched taxa and blue points denote normal-enriched taxa. (E) Pair-centered CLR heatmap of nominally significant species identified by DESeq2 p < 0.05, including 19 tumour-enriched species and 17 normal-enriched species, across the same matched normal-adjacent and tumour samples, shown and interpreted as in panel B. (F) Lollipop plot showing ANCOM-BC2 effect sizes for the same nominally significant species as natural-log fold changes, with red indicating tumour-enriched species and blue indicating normal-enriched species, interpreted as in panel C. Significance symbols indicate paired DESeq2 p-values: *** p < 0.001, ** p < 0.01 and * p < 0.05.

**Table 2:** Tumour- and normal-enriched genera identified by paired differential abundance analysis; Genera were selected using paired DESeq2 p < 0.05. Effect sizes are ANCOM-BC2 natural-log coefficients for tumour relative to normal-adjacent tissue. Phylum assignments follow Supplementary Table S4.

| **Genus** | **Direction** | **Phylum** | **DEseq2 p-value** | **ANCOM-BC2 ln FC** |
|---|---|---|---|---|
| *Moraxella* | Tumour-enriched | Proteobacteria | 0.029577 | 1.024005 |
| *Stenotrophomonas_A* | Tumour-enriched | Proteobacteria | 0.014132 | 0.887931 |
| *Bacteroides_H* | Tumour-enriched | Bacteroidota | 0.011136 | 1.016683 |
| *Companilactobacillus* | Tumour-enriched | Firmicutes | 0.0068313 | 0.868800 |
| *CADEDH01* | Tumour-enriched | Actinobacteriota | 0.013250 | 0.937732 |
| *Litorilinea* | Tumour-enriched | Chloroflexota | 0.012587 | 0.948396 |
| *Microcystis* | Tumour-enriched | Cyanobacteria | 0.034142 | 0.957741 |
| *Epulopiscium_A* | Tumour-enriched | Firmicutes_A | 0.024005 | 0.950127 |
| *Bacillus_A* | Tumour-enriched | Firmicutes | 0.0051040 | 0.949948 |
| *Paludifilum* | Tumour-enriched | Firmicutes | 0.038054 | 0.959539 |
| *Alloprevotella* | Tumour-enriched | Bacteroidota | 0.015861 | 0.863436 |
| *Odoribacter* | Tumour-enriched | Bacteroidota | 0.016408 | 0.988293 |
| *Velocimicrobium* | Tumour-enriched | Firmicutes_A | 0.033774 | 0.805038 |
| *Parvularcula* | Tumour-enriched | Proteobacteria | 0.046638 | 0.765361 |
| *MTP4* | Tumour-enriched | Halobacteriota | 0.038011 | 1.288174 |
| *SCSIO-52915* | Tumour-enriched | Actinobacteriota | 0.0073468 | 1.078040 |
| *Nitrosocosmicus* | Tumour-enriched | Thermoproteota | 8.2164 × 10□□ | 1.808815 |
| *Desemzia* | Normal-enriched | Firmicutes | 0.0057741 | −0.700257 |
| *Bacillus_J* | Normal-enriched | Firmicutes | 0.0072873 | −0.998944 |
| *Yonghaparkia* | Normal-enriched | Actinobacteriota | 0.021337 | −0.477793 |
| *Acidipropionibacterium* | Normal-enriched | Actinobacteriota | 0.035393 | −0.372308 |
| *Methanobrevibacter* | Normal-enriched | Methanobacteriota | 0.037429 | −0.687962 |

Among the tumour-enriched genera, *SCSIO-52915*, *Bacillus_A, Companilactobacillus, Moraxella,* and *Nitrosocosmicus* showed positive ANCOM-BC2 effect sizes with DESeq2 p < 0.05 (Table 2). *Nitrosocosmicus*, an ammonia-oxidising archaeon, was retained as a biologically notable tumour-enriched taxon because of its relevance to nitrogen metabolism and environmental exposure. Other tumour-enriched genera showing the same direction of change across both methods included *Bacillus_A, Bacteroides_H, Alloprevotella, Moraxella, Companilactobacillus, Stenotrophomonas_A, Litorilinea, Paludifilum, Parvularcula,* and *Odoribacter*. The normal-enriched genera included *Bacillus_J, Desemzia, Methanobrevibacter, Yonghaparkia, and Acidipropionibacterium*.

The species-level analysis showed a similar pattern, identifying 36 nominally significant species, including 19 tumour-enriched and 17 normal-enriched species (Figure 2D-F; Supplementary Table S1). Tumour-enriched species included *Nitrosocosmicus oleophilus, Bacillus_A cereus, Alloprevotella tannerae, Companilactobacillus mindensis,* and *Odoribacter laneus*. In contrast, alpha diversity, measured using richness, Shannon diversity, and inverse Simpson index, did not differ significantly between tumour and normal-adjacent tissues at either genus or species level (Supplementary Figure S2). This indicates that tumour and normal-adjacent tissues did not differ in overall microbial diversity, but instead differed mainly in the relative abundance and composition of specific taxa.

### db-RDA Reveals Tumour-Normal Compositional Shifts After Accounting for Inter-Patient Variation

To compare overall microbial composition between tumour and matched normal-adjacent tissues, Aitchison distances were first calculated from CLR-transformed genus abundance data. These distances were then used for PCoA to visualise how samples clustered based on their microbial profiles. When all 534 filtered genera were included, PCoA did not show clear tumour-normal separation. Instead, samples were mainly grouped by patient identity, and the tumour-normal effect was not significant (marginal PERMANOVA R² = 0.019, p = 0.297; Figure 3A).

**Figure 3:**
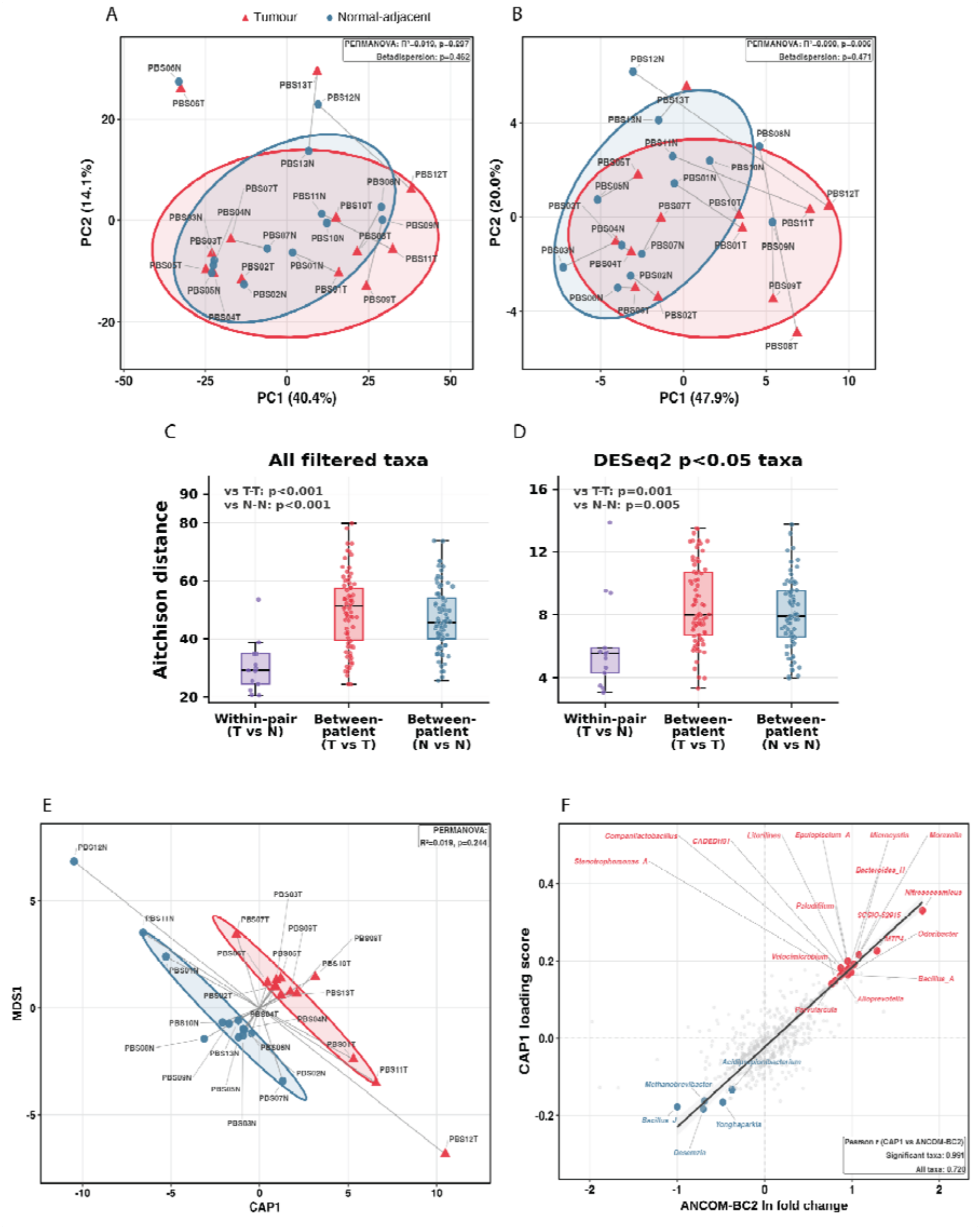
Compositional ordination and cross-method convergence of NSCLC genus-level signals. (A) Aitchison principal coordinates analysis of all filtered genera. Grey lines connect matched patient pairs. (B) Aitchison principal coordinates analysis of the nominally significant DESeq2 genus subset. Grey lines connect matched patient pairs. (C) Aitchison distance distributions for matched tumour-normal pairs, between-patient tumour-tumour comparisons, and between-patient normal-normal comparisons using the full filtered genus matrix. (D) Aitchison distance distributions for the same comparisons using the DESeq2-significant genus subset. (E) Patient-partialled db-RDA at the genus level, with Group as the constrained variable and Patient included as a conditioning factor. CAP1 represents the component of community variation attributable to tumour versus normal-adjacent tissue after accounting for inter-patient variation. The second displayed coordinate, labelled CAP2, is the first residual ordination axis (MDS1), rather than a second constrained tumour-versus-normal axis. (F) Relationship between CAP1 loadings from patient-partialled db-RDA and ANCOM-BC2 log2 fold changes across 534 genera. Red points denote DESeq2 tumour-enriched genera and blue points denote normal-enriched genera. CAP1 loading and ANCOM-BC2 effect size showed a strong positive Pearson correlation among significant taxa (r = 0.991) and across all tested taxa (r = 0.720).

The same analysis was then repeated using the 22 nominally significant DESeq2 genera. In this differential subset, tumour and normal-adjacent tissues separated clearly (R² = 0.090, p = 0.006; Figure 3B). Beta-dispersion was not significantly different between tumour and normal groups in either analysis (p ≥ 0.05), indicating that the separation reflected a directional shift in microbial composition rather than unequal variability between groups (Figure 3A and 3B).

Aitchison distance comparisons further showed that paired tumour and normal samples from the same patient were more similar to each other than samples from different patients. Within-pair tumour-normal distances (n = 13) were significantly shorter than between-patient tumour-tumour and normal-normal distances (n = 78 each), both in the full 534-genus matrix and in the 22-genus nominally significant subset (Wilcoxon p ≤ 0.005 throughout; Figure 3C and 3D; Supplementary Figure S3C and S3D). This indicates patient identity as a dominant source of variation, supporting the use of paired and patient-adjusted analyses throughout.

Therefore, db-RDA was performed to test tumour-normal separation after accounting for inter-patient variation. In this analysis, the effect of patient was first adjusted for, so that the tumour-normal axis represented variation linked to tissue type rather than baseline differences between patients. The patient-adjusted db-RDA produced one constrained tumour-normal axis, explaining 1.9% of genus-level variance (p = 0.244; Figure 3E) and 1.8% of species-level variance (p = 0.377; Supplementary Figure S3E).

Although the constrained variance was modest, CAP1 taxon loadings showed strong agreement with independent ANCOM-BC2 effect sizes. At the genus level, the correlation was r = 0.720 across all taxa and r = 0.991 among nominally significant DESeq2 taxa (Figure 3F). At the species level, the corresponding correlations were r = 0.677 and r = 0.973 (Supplementary Figure S3F). This strong agreement indicates that ordination and paired differential abundance analysis captured the same tumour-associated compositional shift.

### Taxonomy-Derived Grouping Identifies Coordinated Tumour-Associated Clades

To determine whether the taxa contributing most strongly to tumour-normal separation were taxonomically related, 99 of the 100 genera with |CAP1| loading ≥ 0.10 were represented in a taxonomy-derived tree. These genera were then grouped using UPGMA clustering of cophenetic distances at a cut height of 3.0. This produced 50 taxonomic groups: 31 tumour-associated, 12 normal-associated and 7 mixed groups. Abyssibacter (CAP1 = +0.119038) was retained as an unassigned genus in Supplementary Table S4. C50 contained 21 genera spanning multiple phyla, with its lowest common ancestor resolving only to Root. It was retained as an unresolved mixed taxonomic group and was not interpreted as a resolved phylogenetic clade. Tumour-associated clades contained genera with positive CAP1 loadings, normal-associated clades contained genera with negative CAP1 loadings, and mixed clades contained both directions.

Twenty taxonomic groups contained two or more genera, comprising seven tumour-associated, six normal-associated and seven mixed groups. Among these, four clades showed the strongest and most consistent tumour-associated pattern: C6, belonging to *Bacteroidales* and containing *Alloprevotella, Bacteroides_H, Gabonibacter*, and *Odoribacter*; C11, belonging to *Bacillales* and containing *Bacillus*_*A* and *Fredinandcohnia*; C20, belonging to Cyanobacteriales and containing *Crocosphaera* and Microcystis; and C36, belonging to *Burkholderiaceae* and containing *Pelistega*, *Saezia*, and *Solimicrobium*. Three additional tumour-associated clades, C1, C13 and C39, showed weaker internal coherence and were retained only for completeness. C1 belonged to *Acetobacteraceae* and contained *Acetobacter* and *Roseomonas_B*. Six normal-associated clades, C2, C3, C4, C7, C14 and C22, represented the opposite pattern. C14 belonged to *Carnobacteriaceae* and contained *Carnobacterium_A* and *Desemzia*. The seven mixed groups were C5, C8, C9, C16, C19, C25 and C50 (Figure 4A-E; Table 3; Supplementary Table S4).

**Figure 4:**
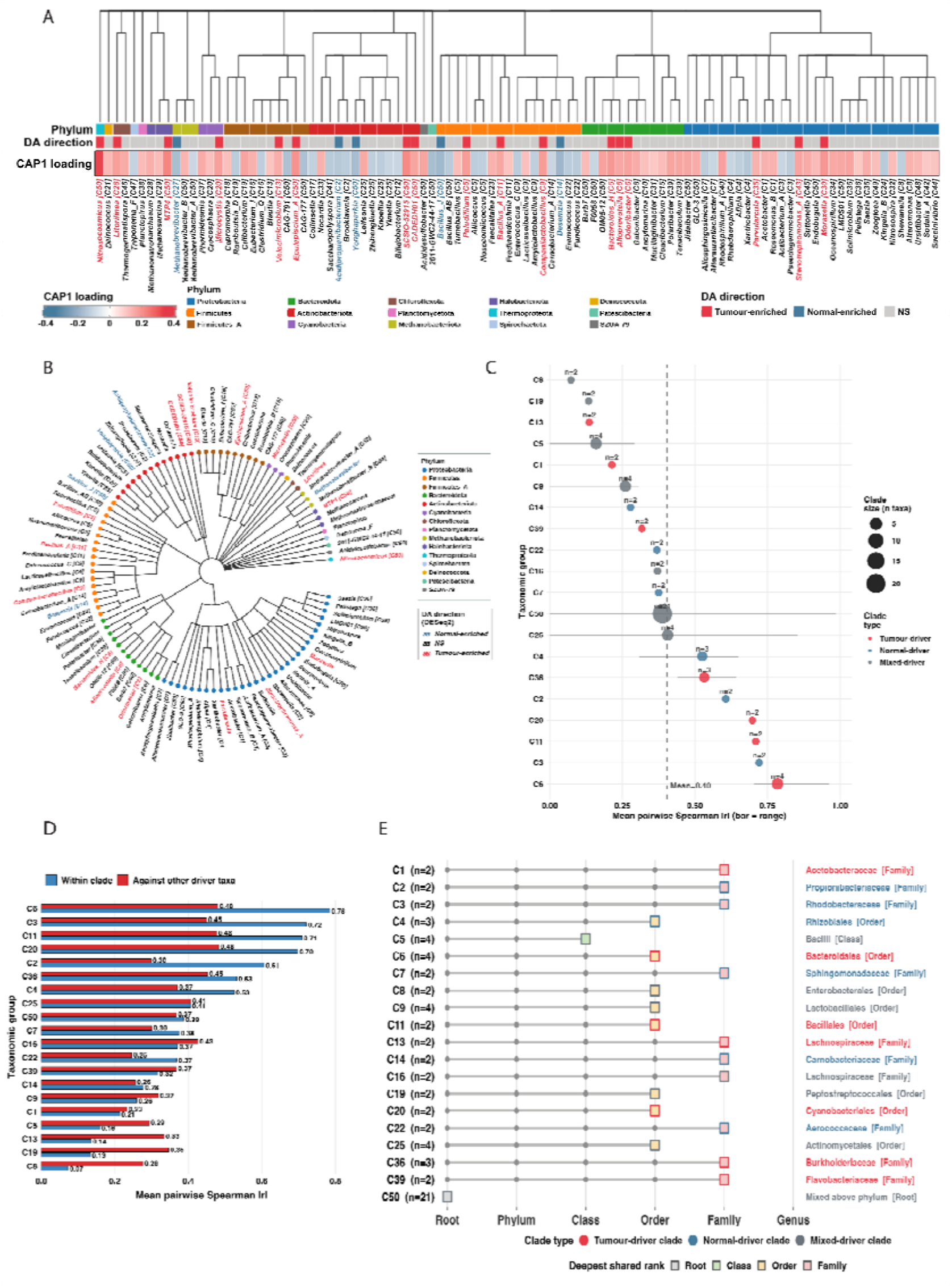
Taxonomy-derived structure and coherence of CAP1-associated groups in NSCLC. (A) Annotated horizontal dendrogram of CAP1-associated genera, with taxa assigned to taxonomy-derived groups and displayed above a one-row heatmap of CAP1 loadings. The upper annotation tracks phylum and differential abundance direction. Positive CAP1 loadings indicate tumour association and negative CAP1 loadings indicate normal association. (B) Circular taxonomy-derived tree of CAP1-associated genera, with tip colours indicating phylum and labels coloured by differential abundance direction. Clade labels denote taxonomic group membership. (C) Intra-clade co-abundance strength of taxonomic groups. Each point represents one multi-taxon clade, plotted by the mean pairwise absolute Spearman correlation, |ρ|, among member taxa. Horizontal bars show the range of pairwise correlations within each clade, and point size indicates the number of taxa in the clade. Colours indicate clade type based on CAP1 loading direction: tumour-associated clades contain only positive-loading taxa, normal-associated clades contain only negative-loading taxa, and mixed clades contain both positive- and negative-loading taxa. The dashed vertical line indicates the overall mean intra-clade co-abundance strength. (D) Comparison of within-clade co-abundance versus co-abundance with other CAP1-associated taxa. Blue bars show the mean pairwise absolute Spearman correlation among taxa within each clade, while red bars show the mean correlation between taxa in that clade and all other CAP1-associated taxa outside the clade. Higher within-clade values indicate stronger internal coherence relative to the broader CAP1-associated taxon background. (E) Lowest common ancestor resolution of multi-taxon clades. Each row represents one clade and shows the taxonomic path from root to genus. The square marks the deepest shared taxonomic rank among taxa in that clade, and the label on the right gives the corresponding lowest common ancestor name and rank. Colours indicate clade type: tumour-associated, normal-associated, or mixed. C50 contains 21 genera spanning multiple phyla and resolves only to Root. Its mixed classification refers to the presence of both positive and negative CAP1 loadings; it does not indicate a resolved phylogenetic clade.

**Table 3:** Multi-genus taxonomic groups with patient-level abundance consistency.

| **Clade** | **Type** | **LCA taxon** | **Member genera** | **Number of taxa in each clade (n)** | **Mean \|ρ\|** | **Pairs matching expected direction** |
|---|---|---|---|---|---|---|
| **C11** | Tumour | *Bacillales* | *Bacillus_A; Fredinandcohnia* | 2 | 0.709 | 12/13 (92.3%) |
| **C6** | Tumour | *Bacteroidales* | *Alloprevotella; Bacteroides_H; Gabonibacter; Odoribacter* | 4 | 0.785 | 9/13 (69.2%) |
| **C20** | Tumour | *Cyanobacteriales* | *Crocosphaera; Microcystis* | 2 | 0.698 | 9/13 (69.2%) |
| **C36** | Tumour | *Burkholderiaceae* | *Pelistega; Saezia; Solimicrobium* | 3 | 0.532 | 8/13 (61.5%) |
| **C22** | Normal | *Aerococcaceae* | *Eremococcus; Fundicoccus* | 2 | 0.369 | 11/13 (84.6%) |
| **C3** | Normal | *Rhodobacteraceae* | *Actibacterium_A; Pseudogemmobacter* | 2 | 0.721 | 8/13 (61.5%) |
| **C2** | Normal | *Propionibacteriaceae* | *Acidipropionibacterium; Brooklawnia* | 2 | 0.606 | 9/13 (69.2%) |
| **C4** | Normal | *Rhizobiales* | *Afipia; Rhabdaerophilum; Xanthobacter* | 3 | 0.525 | 9/13 (69.2%) |
| **C7** | Normal | *Sphingomonadaceae* | *Allosphingosinicella; Alteraurantiacibacter* | 2 | 0.375 | 8/13 (61.5%) |

The four main tumour-associated clades showed strong within-clade co-abundance, meaning that genera within the same clade tended to increase or decrease together across tumour and normal samples. The mean absolute Spearman correlations were 0.785 for C6, 0.709 for C11, 0.698 for C20, and 0.532 for C36 across all 26 tumour and normal samples. Within C6, the strongest pairwise association was observed between *Bacteroides_H* and *Gabonibacter* (ρ = 0.961). Normal-associated clades also showed coordinated abundance patterns, including C3 (mean |ρ| = 0.721) and C2 (mean |ρ| = 0.606) (Figure 4C-D). These findings indicate that taxonomically related taxa behaved as coordinated microbial groups rather than isolated single-taxon signals (Figure 4C and 4D).

Patient-level analysis further showed that the tumour-associated clades were consistently higher in tumour tissue across most matched pairs. C11 was tumour-higher in 12 of 13 pairs (92.3%), C6 and C20 were each tumour-higher in 9 of 13 pairs (69.2%), and C36 was tumour-higher in 8 of 13 pairs (61.5%) (Figure 5A-C; Table 3). At the individual taxon level, *Alloprevotella* was higher in tumour tissue in 12 of 13 pairs, while *Bacillus_A* and *Bacteroides_H* were each tumour-higher in 10 of 13 pairs. Most other members of these clades were tumour-higher in 7-9 of 13 matched pairs (Supplementary Table S2).

**Figure 5:**
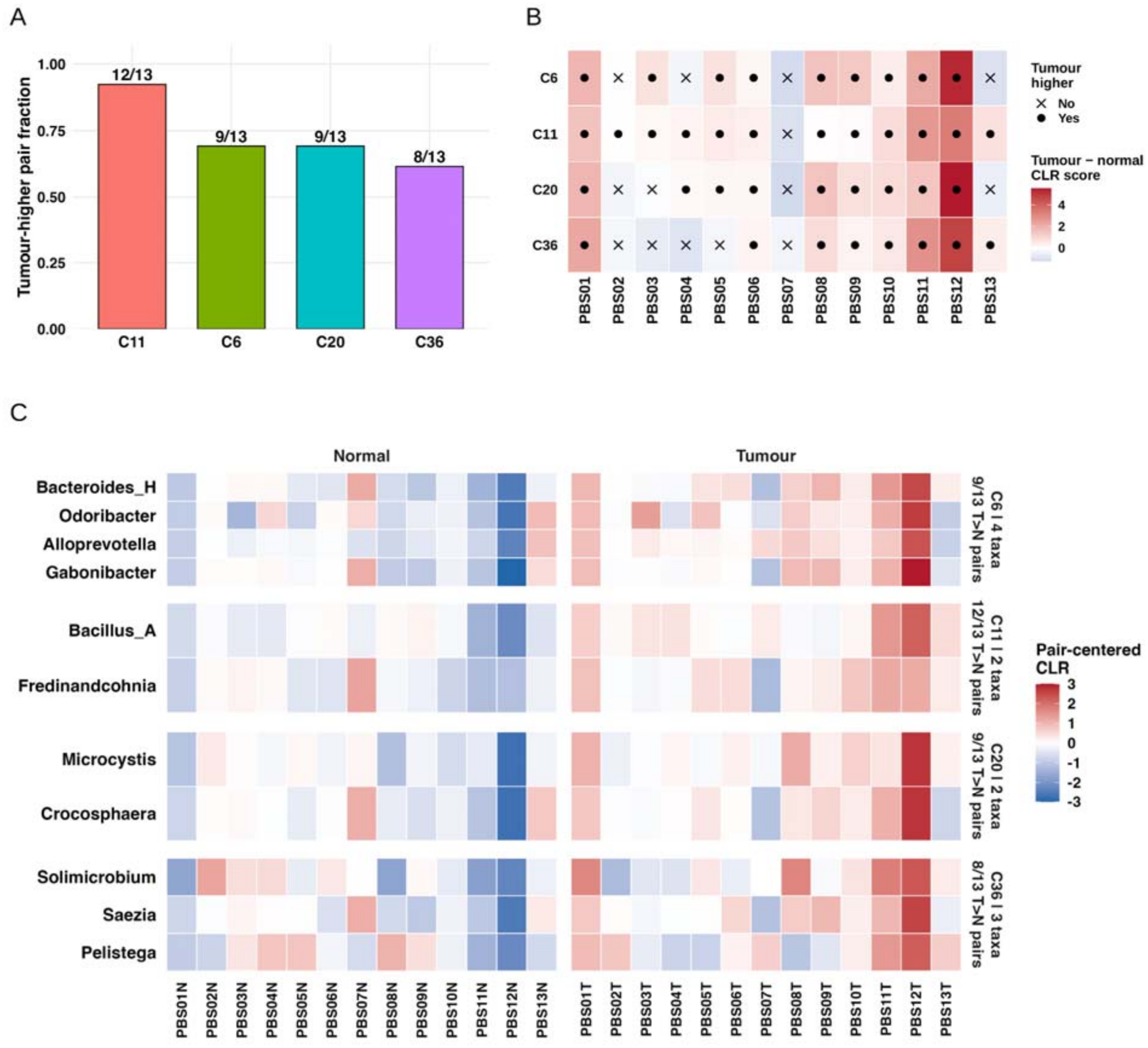
Patient-level consistency of tumour-associated clades in NSCLC. (A) Fraction of matched pairs in which each of the four main tumour-associated clades (C6, C11, C20, C36) showed higher abundance in tumour than in normal-adjacent tissue across 13 patient pairs. (B) Patient-level directionality of tumour-normal CLR differences for the same four tumour-associated clades across the paired cohort. Filled circles indicate tumour-higher abundance, whereas crosses indicate normal-higher abundance. Background colour denotes the magnitude and direction of the tumour-minus-normal CLR score. (C) Pair-centred CLR heatmap for taxa belonging to the four main tumour-associated clades across 13 matched normal-adjacent and tumour sample pairs. Values were centred within each patient pair to remove baseline abundance differences, such that positive values indicate relative tumour enrichment and negative values indicate relative normal enrichment.

### Tumour Tissue Shows a Denser Co-occurrence Network with Highly Connected Tumour-Associated Taxa

To examine whether CAP1-associated taxa showed coordinated abundance patterns, Spearman correlation networks were constructed using CLR-transformed abundances. In these networks, taxa were represented as nodes, and taxon pairs with strong abundance correlations were represented as edges (|ρ| ≥ 0.40).

First, a combined network was constructed using all 26 tumour and normal samples to identify the most highly connected taxa. Highly connected taxa were defined as taxa with many co-abundance connections in the network. Among the 17 most highly connected taxa, 15 had positive CAP1 loadings, including *Nitrosocosmicus* (CAP1 = 0.331), *MTP4*, *Moraxella*, and *Epulopiscium_A*. Only two highly connected taxa, *Knoellia* and *Yonghaparkia*, had negative CAP1 loadings (Supplementary Table S3). All taxa with degree at least as high as the 15th-ranked taxon were retained, including ties, giving 17 hubs with degree ≥ 62. This indicates that tumour-associated taxa occupied more central positions within the microbial co-abundance network (Figure 6A).

**Figure 6:**
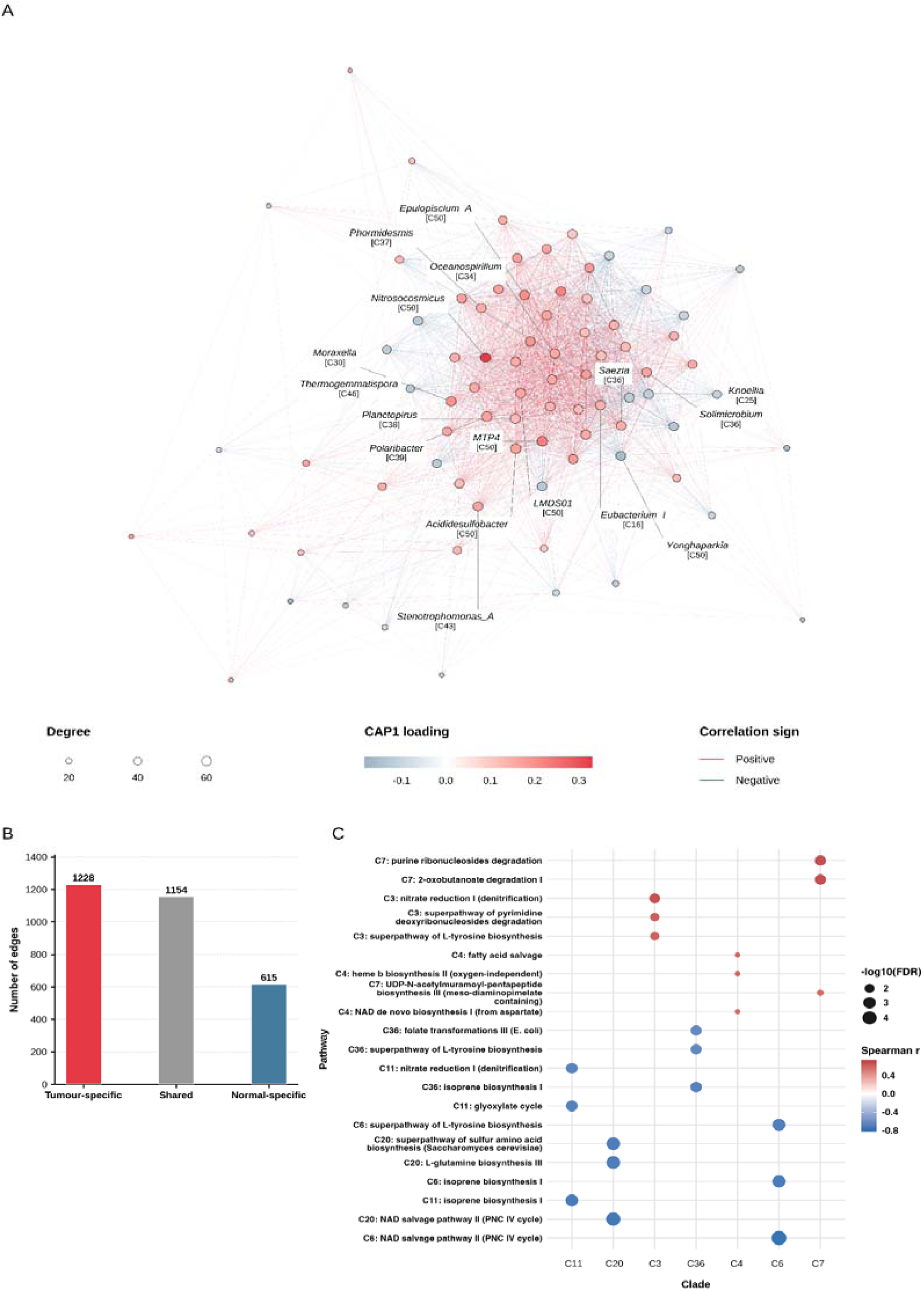
Co-occurrence network of CAP1-associated taxa and clade-associated functional signatures in NSCLC. (A) Combined co-occurrence network of CAP1-associated genera across all 26 tumour and normal-adjacent samples. The artwork shows the induced network of the 80 highest-degree genera, containing 1,910 edges. Nodes represent genera, node colour indicates CAP1 loading, and node size is proportional to degree in the displayed network. Labels include taxonomic group membership. Edges represent pairwise Spearman correlations with |ρ| ≥ 0.40, with edge colour denoting positive or negative association. Hub selection used the full loading-qualified network and included all ties at the 15th-ranked degree cutoff, yielding 17 hubs with degree ≥ 62: 15 CAP1-positive and two CAP1-negative (Supplementary Table S3). (B) Classification of co-abundance connections in tumour-only and normal-adjacent-only networks. Networks were reconstructed separately in tumour-only (n = 13) and normal-adjacent-only (n = 13) samples, and connections were classified as tumour-specific, shared, or normal-specific according to whether they were detected only in tumour, in both groups, or only in normal-adjacent samples. (C) Bubble plot of representative concordant MetaCyc clade-pathway associations across seven selected clades. Each row denotes a pathway and each column denotes a clade. Dot size corresponds to −log10 of the clade-level BH-adjusted q-value, and dot colour indicates the direction and magnitude of the clade-pathway Spearman correlation. Both positive and negative correlations are displayed. Only pathways showing significant clade-level association (q < 0.05) and concordant tumour-versus-normal community-level direction are displayed. Concordance was based on the direction of the mean paired pathway shift and did not require a statistically significant paired pathway shift (Supplementary Table S5B).

Next, separate networks were constructed using tumour samples alone and normal samples alone across all 100 loading-qualified genera, including the unassigned genus Abyssibacter, to compare tissue-specific co-abundance patterns. The tumour network contained 2,382 connections, whereas the normal network contained 1,769 connections. Of these, 1,228 connections were observed only in tumour tissue, 615 were observed only in normal tissue, and 1,154 were shared between both tissue types (Figure 6B). Thus, tumour tissue contained nearly twice as many tissue-specific microbial associations as normal tissue, suggesting a more connected and reorganised microbial community structure in the tumour microenvironment.

### Tumour- and Normal-Associated Clades Show Distinct Functional Pathway Associations

To understand whether the clades were linked to different microbial functions, the four main tumour-associated clades (C6, C11, C20, and C36) and four normal-associated clades (C2, C3, C4, and C7) were compared with community-level pathway abundances. Clade-pathway correlation testing included 229 KEGG and 249 MetaCyc pathways per taxonomic group, while paired MetaCyc pathway-shift testing covered 480 unstratified pathways. For each clade, mean clade CLR abundance was correlated with KEGG, MetaCyc, and GO-BP pathway CPM values across all 26 tumour and normal samples. Positive clade-pathway correlations were summarised in Supplementary Table S5A, whereas Figure 6C shows selected significant and concordant MetaCyc associations with both positive and negative correlations (Supplementary Table S5B). Positive correlations were concordant when the pathway shifted in the same tissue direction as the clade, whereas negative correlations were concordant when the pathway shifted in the opposite tissue direction.

The tumour-associated clades showed a consistent functional pattern related to respiration, oxidative stress, and genome-level stress responses. In KEGG, all four tumour-associated clades were positively correlated with oxidative phosphorylation (ko00190, ρ = 0.71-0.77) and chemical carcinogenesis-reactive oxygen species (ko05208, ρ = 0.73-0.87). They were also associated with thermogenesis and neurodegeneration-related pathway maps, with correlations reaching ρ = 0.90. These KEGG associations were observed across the four main tumour-associated clades (Supplementary Figure S4A; Supplementary Table S5A).

MetaCyc analysis showed weak positive correlations between tumour-associated clades and aerobic respiration I through cytochrome c (ρ = 0.15-0.29). Additional MetaCyc associations included pentose phosphate pathway, histidine degradation, and GDP-mannose biosynthesis (Supplementary Table S5A). Although these MetaCyc correlations were smaller than the KEGG correlations, they were directionally consistent across the tumour-associated clades. The aerobic-respiration associations did not meet the clade-correlation BH threshold of q < 0.05 and were interpreted descriptively. Supplementary Figure S4B shows the separate set of pathways with significant associations in at least one taxonomic group.

GO-BP analysis further linked tumour-associated clades with DNA recombination, respiratory-chain activity, and hypoxia response. DNA recombination (GO:0006310) showed strong positive correlations across the tumour-associated clades (ρ = 0.82-0.94), along with mitochondrial respiratory chain complex I assembly (GO:0032981, ρ = 0.68-0.81) and response to hypoxia (GO:0001666, ρ = 0.64-0.79) (Supplementary Table S5A). Together, these results suggest that tumour-associated clades were linked to a functional state involving respiration, reactive oxygen species, DNA recombination, and stress adaptation.

In contrast, the normal-associated clades showed a different functional pattern. KEGG associations were centred on peroxisome-related metabolism, fatty-acid degradation, cytochrome-P450 xenobiotic metabolism, glutathione metabolism, nitrogen cycle, and central carbon metabolism. For example, C3 was strongly associated with peroxisome (ρ = 0.84) and nitrogen cycle (ρ = 0.77), while C4 was associated with fatty-acid degradation and cytochrome-P450 pathways (ρ = 0.75).

MetaCyc pathways linked to normal-associated clades included nitrate reduction or denitrification, mixed-acid fermentation, glyoxylate cycle, TCA cycle IV, fatty-acid salvage, and cofactor or nucleotide biosynthesis such as heme b and NAD pathways. GO-BP terms were mainly related to bacterial housekeeping functions, including sugar metabolism, nucleotide metabolism, fatty-acid biosynthesis, heme and cobalamin biosynthesis, and bacterial cytochrome complex assembly.

Overall, the tumour- and normal-associated clades were linked to distinct functional programmes rather than representing a simple increase or decrease of the same microbial community. Tumour-associated clades were mainly connected to respiration, reactive oxygen species, recombination, and hypoxia response, whereas normal-associated clades were connected to metabolic, detoxification, and biosynthetic functions (Supplementary Table S5A). Selected significant signed MetaCyc associations are shown separately in Figure 6C and Supplementary Table S5B.

## Discussions and Conclusions

This study provides a detailed characterisation of the NSCLC tumour microbiome in an understudied Indian population using a matched, resection-based study design. By analysing paired tumour and normal-adjacent lung tissues from the same patients, and by combining host DNA depletion, three-step taxonomic filtering, paired differential abundance testing, compositional analysis, taxonomy-derived grouping, co-occurrence networks, and pathway association analysis, this study aimed to identify microbial signals that are more specifically associated with the tumour microenvironment. The main findings were a reproducible set of 17 tumour-enriched genera, four coordinated tumour-associated phylogenetic clades, a denser tumour co-occurrence network, and functional pathway programmes that differed between tumour and normal-associated clades. Together, these results suggest that the NSCLC tumour microbiome is not simply a passive collection of colonising microbes, but a structured and functionally organised microbial community.

Several findings support the robustness of the analysis. First, the CAP1 loadings from patient-adjusted db-RDA showed strong agreement with independent ANCOM-BC2 effect sizes, especially among significant taxa (Pearson r = 0.991). This agreement suggests that the ordination and differential abundance analyses captured the same tumour-normal microbial shift rather than separate method-specific artefacts. Second, 97.9% of the genera removed during Step 2 filtering showed no significant tumour-normal difference when re-tested using the paired design. This supports the filtering strategy, indicating that shared disease-associated or background signals were removed with minimal loss of tumour-specific information. Third, overall beta-diversity was strongly influenced by patient identity, with tumour and normal samples from the same patient being more similar to each other than samples from different patients. This finding supports the use of paired and patient-adjusted models throughout the study.

A biologically notable tumour-enriched taxon was *Nitrosocosmicus*, an ammonia-oxidising archaeon. This finding is notable in the Indian environmental context, where high levels of air pollution, ammonia, and nitrogen oxide exposure may influence the respiratory microbiome. Ammonia-oxidising archaea have been reported in atmospheric particulate matter, and their metabolic products, including nitrite and reactive nitrogen intermediates, may contribute to DNA damage and carcinogenic processes (Gao et al., 2016; He et al., 2023). Similarly, the presence of *Cyanobacteriales* members such as *Crocosphaera* and *Microcystis* in tumour-associated clade C20 may reflect inhalation exposure to cyanobacterial aerosols, particularly in polluted environmental settings (Plaas & Paerl, 2021). In contrast, common upper-airway-associated genera such as *Streptococcus*, *Veillonella*, and *Prevotella*, which are often reported in lung microbiome studies, were not dominant in the tumour-enriched set. This may reflect the effect of the filtering strategy in reducing oropharyngeal and pan-disease background signals, which are known concerns in bronchoscopy-derived lung microbiome studies (Cao et al., 2024).

A major finding of this study is that several tumour-associated taxa formed taxonomy-derived groups. Several of these groups showed shared abundance patterns. The four main tumour-associated clades - C6 *Bacteroidales*, C11 *Bacillales*, C20 *Cyanobacteriales*, and C36 *Burkholderiaceae* - showed mean absolute intra-clade Spearman correlations ranging from 0.532 to 0.785. On evaluating, the underlying correlations confirmed that all 11 correlations between pairs of member genera were positively related. Their mean signed correlations ranged from +0.532 to +0.785, indicating that member genera tend to vary together in relative abundance across samples. These clades were also higher in tumour tissue in most paired samples, with higher frequency, ranging in tumor from 61.5% to 92.3%. Here, “higher” means that the mean centred log-ratio (CLR) value of the clade’s member genera was greater in tumour than in the matched normal-adjacent tissue, reflecting relative abundance rather than absolute microbial load. Together, these findings suggest that related taxa may respond similarly to conditions within the tumour microenvironment. However, these correlations do not demonstrate that the taxa interact or act together, nor do they establish any mechanism underlying their shared abundance patterns. Grouping taxa by phylogenetic relatedness therefore provides a biological interpretation of shared abundance patterns alongside individual-taxon findings, which can be sensitive to noise in low-biomass microbiome data.

The functional analysis further showed that tumour and normal-associated clades were linked to distinct pathways. Across KEGG, MetaCyc, and GO-BP, the tumour-associated clades were consistently associated with pathways related to respiration, reactive oxygen species, DNA recombination, and hypoxia response. These included oxidative phosphorylation and chemical carcinogenesis-reactive oxygen species in KEGG, aerobic respiration through cytochrome c in MetaCyc, and DNA recombination, Complex I-related activity, and hypoxia response in GO-BP. These pathways are biologically relevant because oxidative stress, DNA damage, hypoxia, and altered respiratory metabolism are important processes of cancer biology. They are also linked to processes such as inflammation, immune suppression, tumour progression, and therapy resistance (Du et al., 2025; C. Zhu et al., 2016).

In contrast, the normal-associated clades showed a different functional pattern. These clades were linked to pathways involved in peroxisomal β-oxidation, cytochrome-P450 xenobiotic metabolism, fatty-acid degradation, nitrogen metabolism, fermentation, glyoxylate cycle activity, and cofactor or nucleotide biosynthesis. These functions are more relevant to metabolic maintenance, detoxification, and bacterial housekeeping activities in relatively normal lung tissue. Therefore, the tumour and normal-associated clades do not appear to represent a simple increase or decrease of the same microbial community. Instead, they suggest two distinct microbial functional states: one associated with the tumour microenvironment and another associated with normal-adjacent lung tissue.

Overall, this study shows that the NSCLC tumour microenvironment in this Indian cohort contains a reproducible, taxonomically structured, and functionally distinct microbial community. The overall microbial composition of tumour and normal-adjacent tissues was not completely different; rather, the differences were seen in the relative abundance, coordination, and functional associations of specific taxa. Finally, tumour-associated microbes are unlikely to be incidental residents alone. They appear to organise into coordinated clades with functional links to oxidative, genotoxic, and hypoxic processes that are biologically relevant to tumour biology and may also have implications for immunotherapy response.

Several limitations should be considered. The cohort size was small (n = 13 pairs), which limited statistical power and required the use of raw p-value thresholds rather than relying only on FDR-corrected significance. The analysis also combined different NSCLC histological subtypes, so it was not possible to determine whether the tumour-associated clades are shared across subtypes or whether some are subtype-specific. The study used DNA-based metagenomic profiling, so it cannot distinguish live microbes from extracellular or residual microbial DNA, and pathway results should be interpreted as inferred functional potential rather than confirmed microbial activity. In addition, the study was performed at a single centre and did not include clinical outcome data, limiting conclusions about prognosis or treatment response.

Future studies should validate these findings in larger and geographically diverse NSCLC cohorts, with enough samples to analyse histological subtypes separately. This is based on evidence from studies suggesting microbiome differences based on histopathological subgrouping of lung carcinoma (Gomes et al., 2019). Metatranscriptomic, metaproteomic, or metabolomic approaches will be important to confirm whether the inferred pathways are actively expressed. Spatial methods should also be used to localise tumour-associated microbes within the tumour microenvironment and distinguish true tissue-associated microbes from contaminants or extracellular DNA. A prospective study linking these microbial signatures with immunotherapy response, recurrence, and survival will be needed to determine their clinical relevance. Finally, we find early indications of selective enrichment of certain microbes in cancer that might influence the treatment significantly, as has been reported by other groups (Roberti et al., 2020; Zhao et al., 2025). Therefore, we anticipate host-pathogen interaction studies may form an essential theme in precision oncology.

## Acknowledgements

We sincerely thank **Dr. Amber Rathor** for her valuable guidance and support at critical stages of this work.

## Ethical Approval

The study was approved by the Institutional Ethics Committee of AIIMS, New Delhi (IEC-964/13.01.2023, RP-04/2023).

## Data Availability

The data that support the findings of this study is not publicly available due to the sensitive nature of patient information and ethical restrictions attached to it, but can be made available from the corresponding author at a reasonable request.

## Author Contributions

[DJ]: Conceptualization. [SD, KY, HPS]: Methodology, Investigation. [SD, TC]: Data curation, Formal analysis, Visualization. [DJ, RK]: Validation. [SD, TC, AS]: Software, Formal analysis. [DJ]: Funding acquisition. [DJ, RK, SK, SL]: Project administration, Supervision. [SD, TC]: Writing the original draft. [DJ, RK]: Resources, Supervision. [DJ, RK]: Writing-Reviewing and Editing the draft. All authors reviewed and approved the final manuscript.

## References

1. Aitchison, J. (1982). The Statistical Analysis of Compositional Data. Journal of the Royal Statistical Society: Series B (Methodological), 44(2), 139–160. 10.1111/j.2517-6161.1982.tb01195.x

2. Anderson, M. J. (2001). A new method for non-parametric multivariate analysis of variance. Austral Ecology, 26(1), 32–46. 10.1111/j.1442-9993.2001.01070.pp.x

3. Anderson, M. J., & Willis, T. J. (2003). Canonical Analysis of Principal Coordinates: A Useful Method of Constrained Ordination for Ecology. Ecology, 84(2), 511–525. 10.1890/0012-9658(2003)084[0511:CAOPCA]2.0.CO;2

4. Antonov, M., Csárdi, G., Horvát, S., Müller, K., Nepusz, T., Noom, D., Salmon, M., Traag, V., Welles, B. F., & Zanini, F. (2023). Igraph enables fast and robust network analysis across programming languages (arXiv:2311.10260). arXiv. 10.48550/arXiv.2311.10260

5. Beghini, F., McIver, L. J., Blanco-Míguez, A., Dubois, L., Asnicar, F., Maharjan, S., Mailyan, A., Manghi, P., Scholz, M., Thomas, A. M., Valles-Colomer, M., Weingart, G., Zhang, Y., Zolfo, M., Huttenhower, C., Franzosa, E. A., & Segata, N. (2021). Integrating taxonomic, functional, and strain-level profiling of diverse microbial communities with bioBakery 3. eLife, 10, e65088. 10.7554/eLife.65088

6. Benjamini, Y., & Hochberg, Y. (1995). Controlling the False Discovery Rate: A Practical and Powerful Approach to Multiple Testing. Journal of the Royal Statistical Society: Series B (Methodological), 57(1), 289–300. 10.1111/j.2517-6161.1995.tb02031.x

7. Bolger, A. M., Lohse, M., & Usadel, B. (2014). Trimmomatic: A flexible trimmer for Illumina sequence data. Bioinformatics, 30(15), 2114–2120. 10.1093/bioinformatics/btu170

8. Buchfink, B., Xie, C., & Huson, D. H. (2015). Fast and sensitive protein alignment using DIAMOND. Nature Methods, 12(1), 59–60. 10.1038/nmeth.3176

9. Cao, Y., Xia, H., Tan, X., Shi, C., Ma, Y., Meng, D., Zhou, M., Lv, Z., Wang, S., & Jin, Y. (2024). Intratumoural microbiota: A new frontier in cancer development and therapy. Signal Transduction and Targeted Therapy, 9(1), 15. 10.1038/s41392-023-01693-0

10. Cox, E., Tsuchiya, M. T. N., Ciufo, S., Torcivia, J., Falk, R., Anderson, W. R., Holmes, J. B., Hem, V., Breen, L., Davis, E., Ketter, A., Zhang, P., Soussov, V., Schoch, C. L., & O’Leary, N. A. (2025). NCBI Taxonomy: Enhanced access via NCBI Datasets. Nucleic Acids Research, 53(D1), D1711–D1715. 10.1093/nar/gkae967

11. Du, H., Xu, T., Yu, S., Wu, S., & Zhang, J. (2025). Mitochondrial metabolism and cancer therapeutic innovation. Signal Transduction and Targeted Therapy, 10(1), 245. 10.1038/s41392-025-02311-x

12. Ewels, P., Magnusson, M., Lundin, S., & Käller, M. (2016). MultiQC: Summarize analysis results for multiple tools and samples in a single report. Bioinformatics, 32(19), 3047–3048. 10.1093/bioinformatics/btw354

13. Gao, J.-F., Fan, X.-Y., Pan, K.-L., Li, H.-Y., & Sun, L.-X. (2016). Diversity, abundance and activity of ammonia-oxidizing microorganisms in fine particulate matter. Scientific Reports, 6(1), 38785. 10.1038/srep38785

14. Gomes, S., Cavadas, B., Ferreira, J. C., Marques, P. I., Monteiro, C., Sucena, M., Sousa, C., Vaz Rodrigues, L., Teixeira, G., Pinto, P., Tavares de Abreu, T., Bárbara, C., Semedo, J., Mota, L., Carvalho, A. S., Matthiesen, R., Pereira, L., & Seixas, S. (2019). Profiling of lung microbiota discloses differences in adenocarcinoma and squamous cell carcinoma. Scientific Reports, 9(1), 12838. 10.1038/s41598-019-49195-w

15. Gower, J. C. (1966). Some distance properties of latent root and vector methods used in multivariate analysis. Biometrika, 53(3–4), 325–338. 10.1093/biomet/53.3-4.325

16. He, J., Li, H., Jia, J., Liu, Y., Zhang, N., Wang, R., Qu, W., Liu, Y., & Jia, L. (2023). Mechanisms by which the intestinal microbiota affects gastrointestinal tumours and therapeutic effects. Molecular Biomedicine, 4(1), 45. 10.1186/s43556-023-00157-9

17. Hong, M.-G., Song, E.-J., Yoon, H. J., Chung, W.-H., Seo, H. Y., Kim, D., Lee, D., Seo, J.-G., Lee, H., Kim, S. I., Kim, G. J., Kim, K.-N., Lee, S.-N., Kim, K. S., & Nam, Y.-D. (2025). Clade-specific extracellular vesicles from Akkermansia muciniphila mediate competitive colonization via direct inhibition and immune stimulation. Nature Communications, 16(1), 2708. 10.1038/s41467-025-57631-x

18. Langmead, B., & Salzberg, S. L. (2012). Fast gapped-read alignment with Bowtie 2. Nature Methods, 9(4), 357–359. 10.1038/nmeth.1923

19. Legendre, P., & Anderson, M. J. (1999). Distance-Based Redundancy Analysis: Testing Multispecies Responses in Multifactorial Ecological Experiments. Ecological Monographs, 69(1), 1–24. 10.1890/0012-9615(1999)069[0001:DBRATM]2.0.CO;2

20. Lin, H., & Peddada, S. D. (2024). Multigroup analysis of compositions of microbiomes with covariate adjustments and repeated measures. Nature Methods, 21(1), 83–91. 10.1038/s41592-023-02092-7

21. Love, M. I., Huber, W., & Anders, S. (2014). Moderated estimation of fold change and dispersion for RNA-seq data with DESeq2. Genome Biology, 15(12), 550. 10.1186/s13059-014-0550-8

22. Martiny, H.-M., Munk, P., Fuschi, A., Becsei, Á., Pyrounakis, N., Brinch, C., Joakim Larsson, D. G., Koopmans, M., Remondini, D., Csabai, I., & Aarestrup, F. M. (2025). Geographics and bacterial networks differently shape the acquired and latent global sewage resistomes. Nature Communications, 16(1), 10278. 10.1038/s41467-025-66070-7

23. Paradis, E., & Schliep, K. (2019). ape 5.0: An environment for modern phylogenetics and evolutionary analyses in R. Bioinformatics, 35(3), 526–528. 10.1093/bioinformatics/bty633

24. Parks, D. H., Chuvochina, M., Rinke, C., Mussig, A. J., Chaumeil, P.-A., & Hugenholtz, P. (2022). GTDB: An ongoing census of bacterial and archaeal diversity through a phylogenetically consistent, rank normalized and complete genome-based taxonomy. Nucleic Acids Research, 50(D1), D785–D794. 10.1093/nar/gkab776

25. Plaas, H. E., & Paerl, H. W. (2021). Toxic Cyanobacteria: A Growing Threat to Water and Air Quality. Environmental Science & Technology, 55(1), 44–64. 10.1021/acs.est.0c06653

26. Roberti, M. P., Yonekura, S., Duong, C. P. M., Picard, M., Ferrere, G., Tidjani Alou, M., Rauber, C., Iebba, V., Lehmann, C. H. K., Amon, L., Dudziak, D., Derosa, L., Routy, B., Flament, C., Richard, C., Daillère, R., Fluckiger, A., Van Seuningen, I., Chamaillard, M., … Zitvogel, L. (2020). Chemotherapy-induced ileal crypt apoptosis and the ileal microbiome shape immunosurveillance and prognosis of proximal colon cancer. Nature Medicine, 26(6), 919–931. 10.1038/s41591-020-0882-8

27. Shannon, C. E. (1948). A mathematical theory of communication. The Bell System Technical Journal, 27(3), 379–423. 10.1002/j.1538-7305.1948.tb01338.x

28. Simon Andrews. (2010). Babraham Bioinformatics—FastQC A Quality Control tool for High Throughput Sequence Data. https://www.bioinformatics.babraham.ac.uk/projects/fastqc/

29. Simpson, E. H. (1949). Measurement of Diversity. Nature, 163(4148), 688–688. 10.1038/163688a0

30. Suzek, B. E., Wang, Y., Huang, H., McGarvey, P. B., Wu, C. H., & the UniProt Consortium. (2015). UniRef clusters: A comprehensive and scalable alternative for improving sequence similarity searches. Bioinformatics, 31(6), 926–932. 10.1093/bioinformatics/btu739

31. Tenenbaum, D. (2017). KEGGREST [Computer software]. Bioconductor. 10.18129/B9.BIOC.KEGGREST

32. Wilcoxon, F. (1945). Individual Comparisons by Ranking Methods. Biometrics Bulletin, 1(6), 80–83. 10.2307/3001968

33. Zhao, Y., Yang, Z., Wu, D., & Zhao, H. (2025). Dissecting the intratumoral microbiome landscape in lung cancer. Frontiers in Immunology, 16. 10.3389/fimmu.2025.1614731

34. Zhu, C., Zhu, Q., Wang, C., Zhang, L., Wei, F., & Cai, Q. (2016). Hostile takeover: Manipulation of HIF-1 signaling in pathogen-associated cancers (Review). International Journal of Oncology, 49(4), 1269–1276. 10.3892/ijo.2016.3633

35. Zhu, Q., Huang, S., Gonzalez, A., McGrath, I., McDonald, D., Haiminen, N., Armstrong, G., Vázquez-Baeza, Y., Yu, J., Kuczynski, J., Sepich-Poore, G. D., Swafford, A. D., Das, P., Shaffer, J. P., Lejzerowicz, F., Belda-Ferre, P., Havulinna, A. S., Méric, G., Niiranen, T., … Knight, R. (2022). Phylogeny-Aware Analysis of Metagenome Community Ecology Based on Matched Reference Genomes while Bypassing Taxonomy. mSystems, 7(2), e00167–22. 10.1128/msystems.00167-22

36. 36. Zhu, Q., Mai, U., Pfeiffer, W., Janssen, S., Asnicar, F., Sanders, J. G., Belda-Ferre, P., Al-Ghalith, G. A., Kopylova, E., McDonald, D., Kosciolek, T., Yin, J. B., Huang, S., Salam, N., Jiao, J.-Y., Wu, Z., Xu, Z. Z., Cantrell, K., Yang, Y., … Knight, R. (2019). Phylogenomics of 10,575 genomes reveals evolutionary proximity between domains Bacteria and Archaea. Nature Communications, 10(1), 5477. 10.1038/s41467-019-13443-4

