## Supplementary Figures for "Not Just Passengers: Shotgun Metagenomics Indicates Structured Tumour-Associated Microbiome in Non-Small Cell Lung Carcinoma"

### Supplementary Figure S1

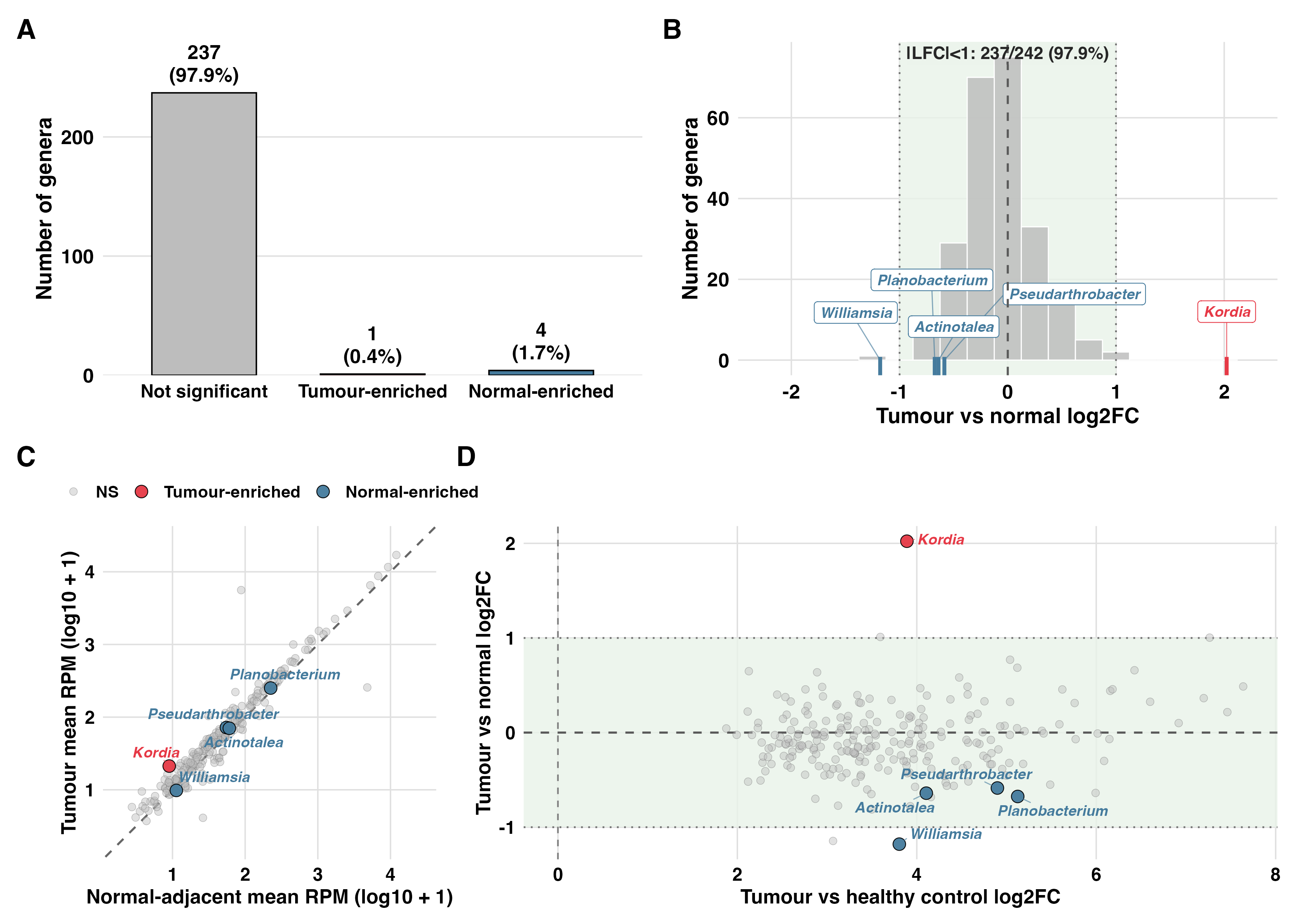

Supplementary Figure S1: Validation of Step 2 taxonomic filtering using paired tumour-versus-normal analysis in NSCLC. (A) Paired DESeq2 analysis of the 242 genera removed in Step 2 because they were enriched in both tumour-versus-control and normal-versus-control contrasts. Of these genera, 237 (97.9%) were not significantly different between tumour and normal-adjacent tissues (raw p ≥ 0.05), whereas one (0.4%) was tumour-enriched and four (1.7%) were normal-enriched (raw p < 0.05). (B) Distribution of unshrunk paired DESeq2 tumour-versus-normal log2 fold changes. The grey histogram represents genera without significant differential abundance, and coloured rug marks identify the five nominally significant genera. The green shaded region indicates |log2FC| < 1, within which 237 of the 242 removed genera (97.9%) fall. (C) Mean genus-level RPM in tumour and normal-adjacent tissues, plotted after log10(RPM + 1) transformation. Each point represents a removed genus, and the dashed diagonal indicates equal mean abundance between tissue groups. (D) Comparison of unshrunk tumour-versus-control and paired tumour-versus-normal DESeq2 log2 fold changes for the removed genera. The green shaded region indicates |tumour-versus-normal log2FC| < 1, and dashed reference lines indicate zero fold change. In (C,D), grey points represent genera without significant paired differential abundance, red points indicate tumour-enriched genera, and blue points indicate normal-enriched genera. All significance classifications use unadjusted DESeq2 p-values; the paired tumour-versus-normal analysis includes 13 patient pairs.

### Supplementary Figure S2

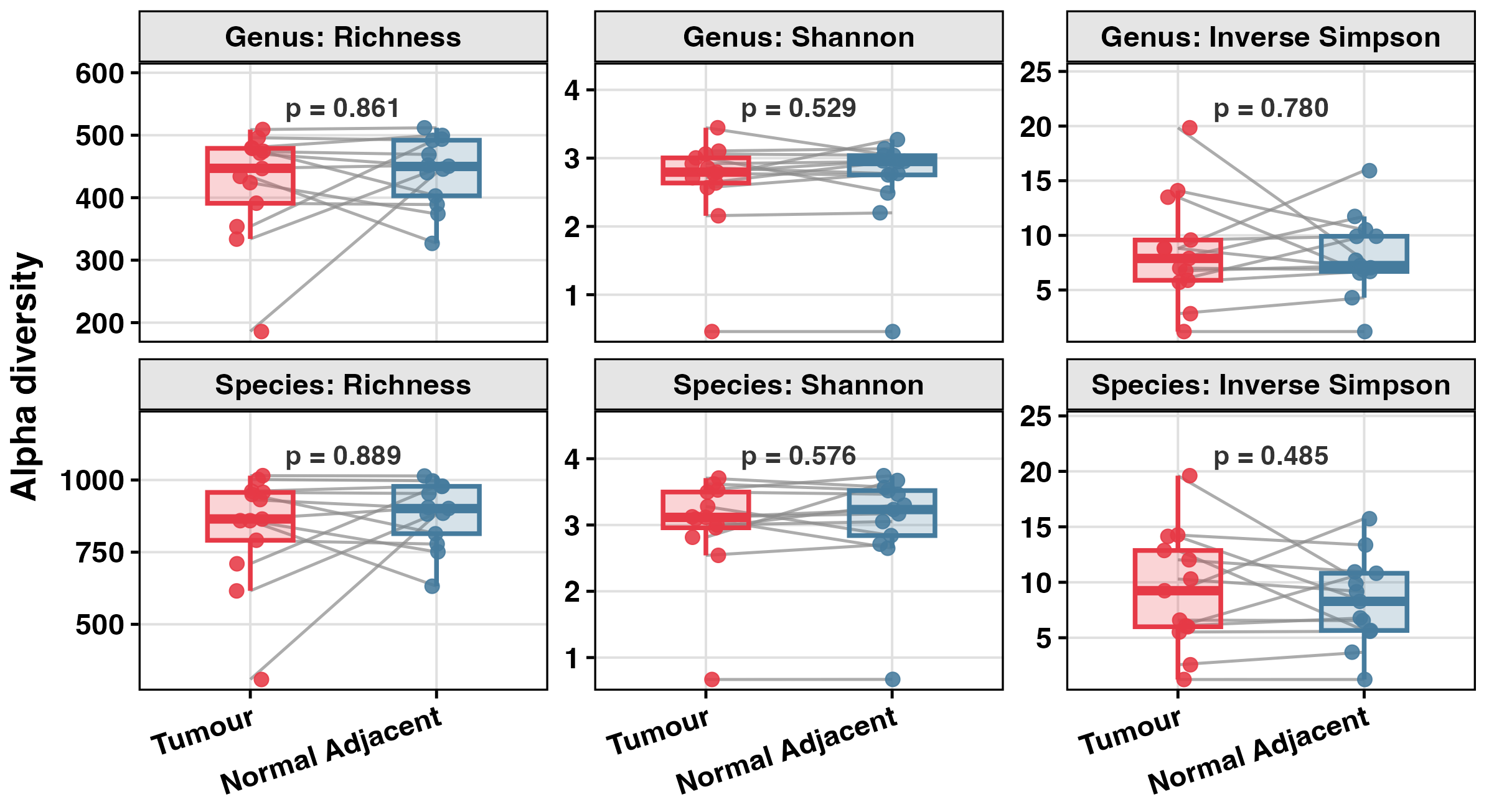

Supplementary Figure S2: Paired comparison of genus- and species-level alpha diversity in NSCLC. The top row, from left to right, shows genus-level richness, Shannon diversity and inverse Simpson diversity, respectively, calculated using the 534 genera retained after Step 3. The bottom row shows the corresponding species-level measures calculated using the 1,048 retained species. Red and blue points represent tumour and normal-adjacent tissues, respectively, from 13 matched patient pairs; grey lines connect samples from the same patient. Boxplots summarise the distributions within each tissue group. Paired two-sided Wilcoxon signed-rank tests (exact = FALSE, with continuity correction) showed no significant differences in genus-level richness (p = 0.861), Shannon diversity (p = 0.529) or inverse Simpson diversity (p = 0.780), or in species-level richness (p = 0.889), Shannon diversity (p = 0.576) or inverse Simpson diversity (p = 0.485).

### Supplementary Figure S3

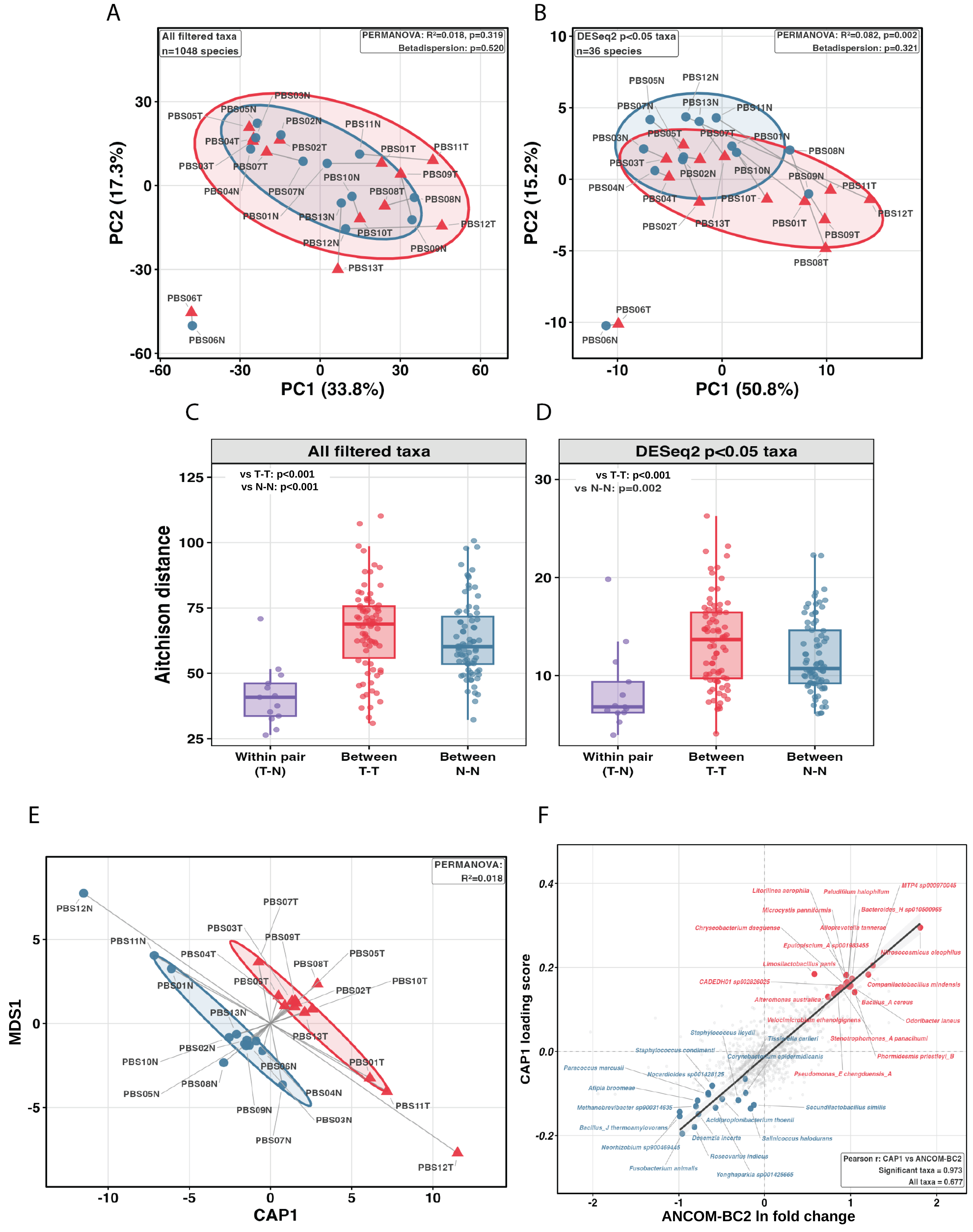

Supplementary Figure S3: Compositional ordination and cross-method convergence of NSCLC species-level signals. (A) Principal coordinates analysis (PCoA) of Aitchison distances calculated from centred log-ratio (CLR)-transformed counts of all 1,048 retained species. (B) Corresponding PCoA restricted to the 36 species identified as nominally significant by paired DESeq2 analysis (raw p < 0.05; 19 tumour-enriched and 17 normal-enriched). CLR uses a pseudocount of 0.5, with centring over the species included in each analysis. Red triangles represent tumour tissues, blue circles represent normal-adjacent tissues, grey lines connect matched samples, and ellipses summarise the group distributions. Axis labels indicate the percentage of variation explained. Marginal PERMANOVA results shown in the artwork are R² = 0.018, p = 0.319 in (A) and R² = 0.082, p = 0.002 in (B), with beta-dispersion p = 0.520 and p = 0.321, respectively. (C,D) Distributions of Aitchison distances for all retained species and the nominally significant subset, respectively. Within-patient tumour-versus-normal distances (13 pairs; purple) are compared with between-patient tumour-versus-tumour and normal-versus-normal distances (78 comparisons each; red and blue, respectively). Annotated p-values are from two-sided Wilcoxon rank-sum tests: in (C), p < 0.001 for both comparisons; in (D), p < 0.001 for tumour-versus-tumour and p = 0.002 for normal-versus-normal. These distance-comparison p-values are descriptive because pairwise distances share samples. (E) Patient-partialled distance-based redundancy analysis (dbRDA) using all 1,048 retained species, with tissue group as the constrained term and patient identity as the conditioning term. Red triangles represent tumour tissues, blue circles represent normal-adjacent tissues, and grey lines connect matched tissues. CAP1 is the constrained tissue-group axis. MDS1 is the first residual ordination axis, rather than a second constrained tissue-group axis. The artwork reports Group R² = 0.018. (F) Relationship between species-level CAP1 loading scores and ANCOM-BC2 natural-log fold changes. Grey points represent the full species set, while red and blue points highlight species identified by paired DESeq2 as tumour-enriched and normal-enriched, respectively, at raw p < 0.05. Pearson correlations are shown for all species (r = 0.677) and the nominally significant subset (r = 0.973). Supplementary Table S1 contains apeglm-shrunken DESeq2 log2 fold changes, which are distinct from the ANCOM-BC2 coefficients plotted here.

### Supplementary Figure S4

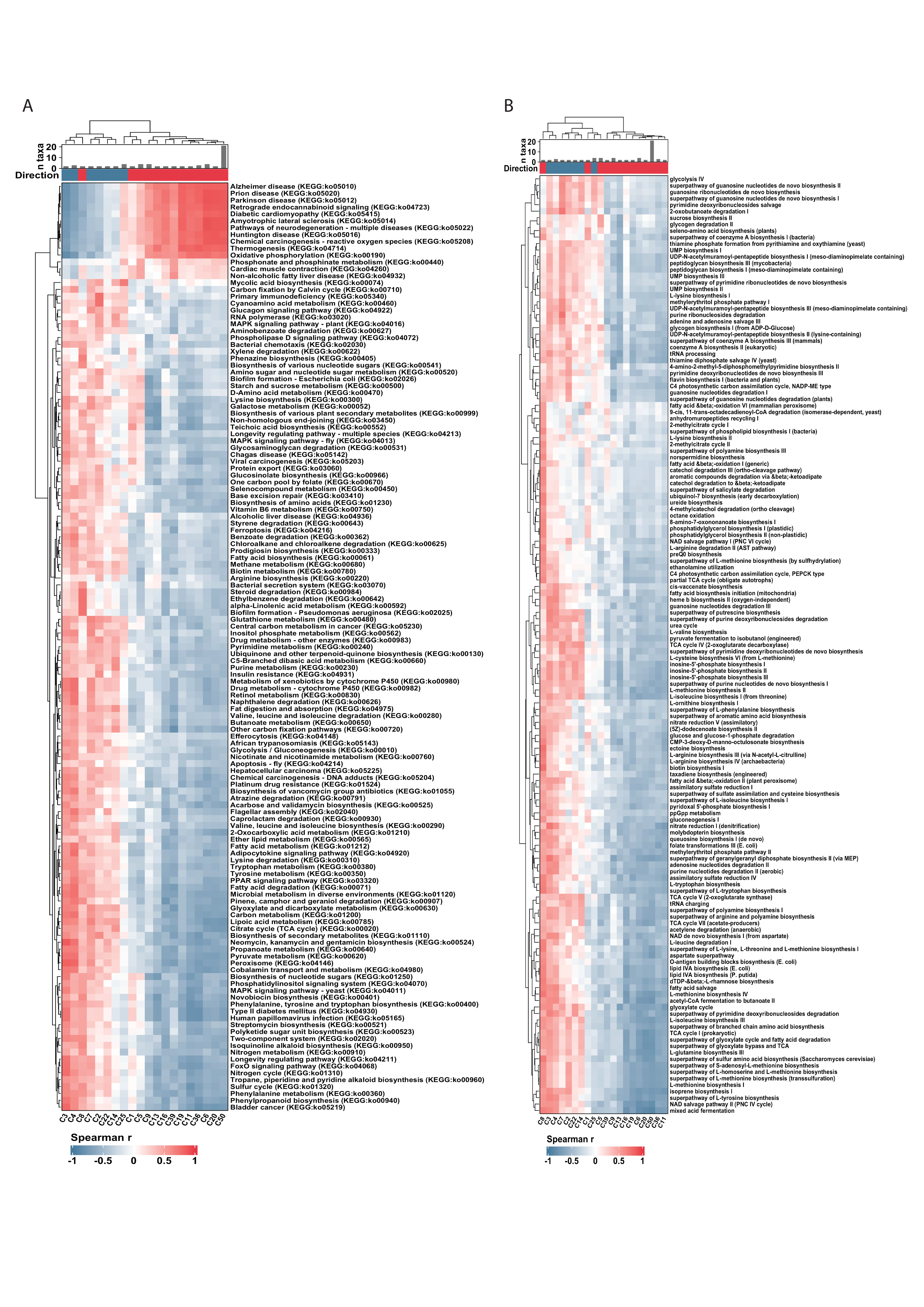

Supplementary Figure S4: Taxonomic-group-associated functional pathway correlations in NSCLC. (A) Heatmap of Spearman correlations between summed member-genus CLR scores and community-level KEGG pathway abundances, expressed as copies per million (CPM), across 26 tissue samples from 13 matched tumour–normal-adjacent pairs. (B) Corresponding heatmap for MetaCyc pathways. Columns represent the 20 taxonomic groups containing at least two genera. Rows represent pathways associated with at least one group at Benjamini–Hochberg-adjusted q < 0.05: 135 KEGG pathways in (A) and 145 MetaCyc pathways in (B). Correlation testing uses the retained 534-genus CLR basis with pseudocount 0.5. Pathways were retained at prevalence ≥ 40% and ranked by variance, up to 300 per database, giving BH testing families of 229 KEGG and 249 MetaCyc pathways within each group. P-values use a two-sided t approximation with 24 degrees of freedom. These pooled correlations do not condition on patient identity. Colours indicate signed Spearman ρ, with red denoting positive and blue denoting negative correlations. Rows and columns are hierarchically clustered. The upper bar annotation indicates member-genus count, and the direction annotation indicates the sign of the summed member CAP1 loadings within each group. Group IDs and full positive-only, negative-only or mixed membership classifications are supplied in Supplementary Table S4. C50 is an unresolved mixed group of 21 genera with LCA Root. Disease-labelled KEGG maps represent community gene-function annotations and do not establish the corresponding host disease processes.
